# Large plasmids of haloarchaea are reservoirs for antiviral defense systems

**DOI:** 10.64898/2026.12.30.777508

**Authors:** Yangyang Wang, Shuyu Li, Qingyue Wang, Jiangling Chen, Jialin Xiang, Kang An, Zhouge Lan, Mart Krupovic, Fabai Wu, Xiangdong Chen, Shishen Du

**Author notes:** **To whom correspondence should be addressed:** Shishen Du State Key Laboratory of Metabolism and Regulation in Complex Organisms, College of Life Sciences, Wuhan University, Wuhan, Hubei, China Xiangdong Chen College of Life Sciences, Wuhan University, Wuhan, Hubei, China.

## Abstract

Cellular organisms are in a continuous arms race with their viruses. Both bacteria and archaea harbor diverse antiviral defense systems to counteract viral infection. However, investigations of defense systems have been primarily focused on bacteria, in part due to the scarcity of genetically tractable archaeal virus-host systems. Here, we established a platform for studying archaeal defense systems using two haloarchaeal species, *Natrinema gari* J7 and *Haloarcula hispanica* ATCC 33960, and their viruses. We find that the large plasmid pJ7-1 of *N. gari* J7-2 harbors six putative defense systems and demonstrate that the plasmid-borne type V BREX and Hachiman systems display antiviral activities. Phylogenetic, sequence and structural modeling analyses suggest that the type V BREX systems are predominantly present in archaea, whereas the Hachiman system displays distinct features compared to the bacterial counterparts. Analysis of the available archaeal genomes and mobilomes further revealed that many putative archaeal defense systems are enriched in large plasmids, especially in haloarchaea, suggesting that large plasmids are reservoirs of antiviral defense systems in archaea. Overall, our study paves the way for the identification and in-depth mechanistic investigation of archaeal defense systems in haloarchaea.

## Introduction

To counteract viral infections, cellular organisms have evolved diverse defense (immune) systems. Conversely, viruses employ various anti-defense systems to overcome host immunity. This “arms race” between cellular organisms and their viruses has been and continues to be a major driving force of evolution^1–3^. For a long time, restriction-modification (RM) and CRISPR-Cas systems were the only defense systems known in prokaryotes (bacteria and archaea)^3,4^. However, over the last decade, more than a hundred novel prokaryotic defense systems have been identified and characterized, revealing a striking diversity and complexity of molecular mechanisms that have evolved at the interface of virus-host interactions^4–7^.

The mechanisms of the prokaryotic antiviral defense systems can be generally categorized into three major modes: (i) direct degradation of viral genomes, as exemplified by the RM and CRISPR-Cas systems^4,7^; (ii) inhibition of the synthesis of viral macromolecules, as exemplified by prokaryotic viperins^8^; and (iii) abortive infection, a common defense strategy employed by many antiviral systems^2,9^. Upon activation, abortive infection systems induce growth arrest or death of infected cells before completion of the viral replication cycle, thereby preventing productive viral propagation and protecting the community^9^. Notably, certain prokaryotic defense systems are direct ancestors of eukaryotic immune systems, such as prokaryotic CBASS systems and the eukaryotic cGAS–STING pathway^10^, prokaryotic Argonaute (pAgo) systems and the eukaryotic RNA interference (RNAi) ^11,12^, antiviral STAND (Avs) systems and eukaryotic NLR-mediated immunity^13^, prokaryotic and eukaryotic viperins^8,14,15^, Thoeris systems and eukaryotic TIR-dependent immune pathways^16^, as well as bacterial gasdermin systems and eukaryotic gasdermin-mediated inflammatory cell death^17,18^. These findings suggest that both eukaryotes and prokaryotes employ similar strategies to combat viral infections^18^. Accordingly, the concept of “ancestral immunity”, which refers to the set of immune modules conserved in both prokaryotes and eukaryotes, has gained broad acceptance^19^.

It is increasingly recognized that both archaea and bacteria harbor numerous defense systems^4,20^. However, mechanistic studies have been primarily focused on bacterial systems, mostly in model bacteria, such as *Escherichia coli* and *Pseudomonas aeruginosa*, where sophisticated genetic tools and large collections of phage isolates are available^7,20^. In contrast, the investigation of archaeal defense systems is limited and lags far behind that of bacterial systems^20,21^. One of the major reasons is that the number of archaeal virus isolates remains minuscule when compared to bacteriophages^21^. Another challenge is that sophisticated genetic manipulation systems have only been established in a few archaeal species^21,22^. Consequently, apart from the more extensively characterized RM and CRISPR-Cas systems, only a handful of archaeal defense systems have been experimentally studied to date^20^. These include the SiAgo system^23^, the type II CBASS system^24^, the NpAgo-PLD system^25^, and the DndCDEA-PbeABCD system^26^. Despite these limitations, studies of these archaeal defense systems have not only provided important insights into virus-host interactions, but also shed light on the origin and evolution of immune systems^14,18^.

Haloarchaea (class Halobacteria, formerly in the phylum Euryarchaeota) are promising candidates for investigation of the diversity and function of archaeal defense systems. First, numerous defense systems have been predicted in their genomes and mobilomes^20,27^. Second, many haloarchaeal viruses have been isolated and characterized^21^, some of which form plaques, facilitating the screens for the sensitivity to diverse defense systems. Third, haloarchaea are relatively easy to cultivate, and sophisticated genetic tools have been developed for several species, including *Haloferax volcanii* DS70, *Haloarcula hispanica* ATCC 33960 and *Natrinema gari* J7^28^ ^30^. *H. volcanii* is the best-studied haloarcheon. However, its use in studies of archaeal defense systems is limited by the scarcity of suitable virus models. In contrast, a number of plaque-forming viruses that infect *H. hispanica* ATCC 33960 have been isolated and characterized, including the alphapleolipovirus HHPV2 and the betapleolipovirus HHPV3^31,32^. Indeed, this strain has been already used as a model to study the CRISPR-Cas system^31^. For *N. gari* J7, two temperate viruses, SNJ1 and SNJ2, have been isolated and characterized in detail^33,34^. As a result, these two haloarchaeal species and their viruses have the potential to serve as models for studying archaeal defense systems.

*N. gari* J7 and its two viruses have been a productive model to investigate the lysis-lysogeny switch and archaeal virus-host interactions^35,36,37^. SNJ1, the founding member of the *Simuloviridae* family, is a temperate virus which persists in *N. gari* J7 cells as a circular episomal provirus (initially discovered as plasmid pHH205, ∼16.3 kb)^33,38^. SNJ2, a member of the *Betapleolipovirus* genus in the family *Pleolipoviridae*, is also a temperate virus, but unlike SNJ1, its genome is integrated in the host chromosome^34,39^. SNJ1 can be induced to replicate robustly and cause cell lysis producing icosahedral virions^33,38^. Upon encountering the host cell, SNJ1 undergoes either the lytic or lysogenic life cycle, and forms turbid plaques^35^. However, if *orf4,* which encodes the master repressor of SNJ1, is mutated, the virus undergoes the lytic pathway and forms clear plaques^35^. SNJ2 can also be induced to replicate robustly, but is released from the cells without causing lysis^34,36^. Notably, diverse combinations of the *N. gari* host and these above mobile genetic elements were able to be constructed, including J7-1, which carries only the SNJ1 provirus pHH205; J7-2, which carries a large plasmid pJ7-1 (∼96 kb) but not pHH205; and CJ7, which carries no plasmids^33,34,37,40^.

In this study, we unexpectedly found that the large plasmid pJ7-1 of *N. gari* J7-2 restricts SNJ1 replication and plasmid transformation. By combining PADLOC-based prediction with manual analysis of adjacent genomic regions^41^, we found that pJ7-1 harbors six putative defense systems, including type V BREX and Hachiman systems, both of which possess unique features compared to the bacterial counterparts. Notably, type V BREX system appears to be largely archaea-specific. We show that the type V BREX system limits the replication of SNJ1 and SNJ2 viruses in *N. gari* J7-2. Although none of the other systems displayed antiviral activity in *N. gari* J7-2, the Hachiman system exhibited broad-spectrum antiviral activity in *H. hispanica,* likely through abortive infection. Analysis of 895 archaeal strains with complete genome sequences revealed that large plasmids of archaea are rich in defense systems, especially in haloarchaea. In conclusion, we found that haloarchaea and their viruses are promising models for validation and in-depth investigation of archaeal defense systems and that large plasmids of archaea carry an arsenal of defense systems.

## Results

### Plasmid pJ7-1 confers resistance to virus infection and plasmid transformation

Strains J7-2 and CJ7 are both susceptible to SNJ1 infection. However, we repeatedly observed that the efficiency of plaquing (EOP) of SNJ1 (a mutant SNJ1 lacking *orf4*, which forms clear plaques, was used throughout the study)^35^ on the lawn of J7-2 was at least 10-fold lower than that on CJ7 (Fig. 1a-c). Since the only difference between the two strains is the presence of the large plasmid pJ7-1 in J7-2^37^, we hypothesized that the genetic determinants influencing the SNJ1 plaquing efficiency are carried by the plasmid. To test this hypothesis, we introduced *pyrF,* a selection marker, into pJ7-1 via homologous recombination and transformed the resulting plasmid pJ7-1*^pyrF^* into CJ7. The transformed strain J7-2* was used as a host for SNJ1 plating. As expected, the EOP of SNJ1 on J7-2* was reduced by about 10-fold compared to that on CJ7 (Fig. 1d), indicating that pJ7-1 confers a low level of protection against SNJ1 infection. To test whether pJ7-1 also restricts plasmid transformation, we compared the transformation efficiency of the shuttle plasmid pFJ6-MCS between J7-2 and CJ7. As shown in Fig. 1e, the transformation efficiency of pFJ6-MCS in J7-2 was approximately 30-fold lower than that in CJ7. Taken together, these results suggest that the large plasmid pJ7-1 restricts both viral infection (SNJ1) and plasmid transformation.

**Fig 1.**
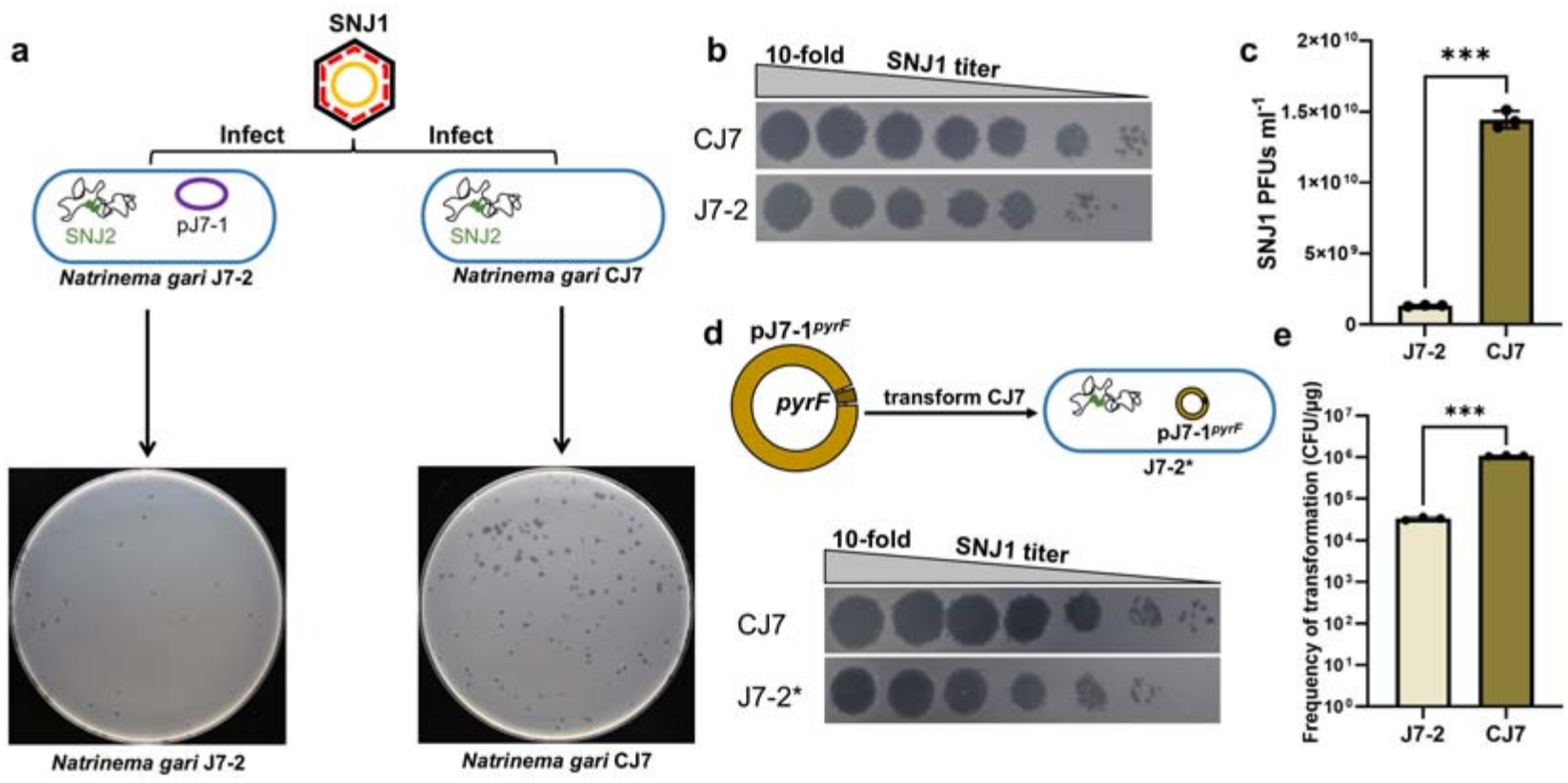
Plasmid pJ7-1 restricts SNJ1 infection and plasmid transformation. **a**, Top, schematic diagram of infection of J7-2 (left) and CJ7 (right) by SNJ1. SNJ2 is a provirus integrated into the J7 chromosome, and the large plasmid pJ7-1 is present in J7-2. Bottom: Plaques formed by SNJ1 infection on lawns of J7-2 and CJ7. **b**, Comparison of the susceptibility of J7-2 and CJ7 to SNJ1 by plaque assays. **c**, Quantitative comparison of the efficiency of plating (EOP) of SNJ1 on J7-2 and CJ7. **d**, Introduction of pJ7-1*^pyrF^* into CJ7 reduces its susceptibility to SNJ1. Top: schematic representation of the introduction of pJ7-1 containing a *pyrF* selectable marker into the uracil-auxotrophic strain of CJ7 (CJ7-F) via transformation. The resulting strain was designated J7-2* to distinguish it from the wild-type J7-2. Bottom: comparison of the susceptibility of strain CJ7 or J7-2* to SNJ1. **e**, Transformation efficiencies of the vector pFJ6-MCS in the uracil-auxotrophic strains of J7-2 (J7-2-F) and CJ7 (CJ7-F). Representative images from three independent biological replicates are shown in **a**, **b**, and **d**. Bars in **c** and **e** show mean ± standard deviation of three independent biological replicates, with individual data points overlaid. Statistical significance was determined using unpaired two-tailed *t*-test: \*\*\**P* < 0.001.

### The large plasmid pJ7-1 encodes a suite of defense systems

To understand how pJ7-1 restricts viral infection and plasmid transformation, we searched for antiviral/anti-plasmid defense systems in pJ7-1 using PADLOC-DB v2.0.0^41^, a widely used platform for the prediction of defense systems. Four defense systems were identified, including type V BREX (Bacteriophage Exclusion), Hachiman, HEC-05 and PDC-S39 (Fig. 2a and Fig. 2b, Table S1). The putative Type V BREX system in pJ7-1 contains seven genes (NCBI gene ID: 13353420-13353417, 13353415, 13353414 and 25138273). Analysis of the gene products showed that they display homology to canonical components of the BREX systems and were therefore designated BrxA, BrxB, BrxC1, BrxC2, PglX, BrxH II and PglZ (Table S2). The putative Hachiman system encoded in pJ7-1 contains two genes (NCBI gene ID: 13353401 and 13353400), whose products are homologous to bacterial HamA and HamB proteins, respectively (Table S2). Both BREX and Hachiman systems have been extensively studied in bacteria^5,42,43^, but their role in archaea remains poorly understood.

**Fig. 2.**
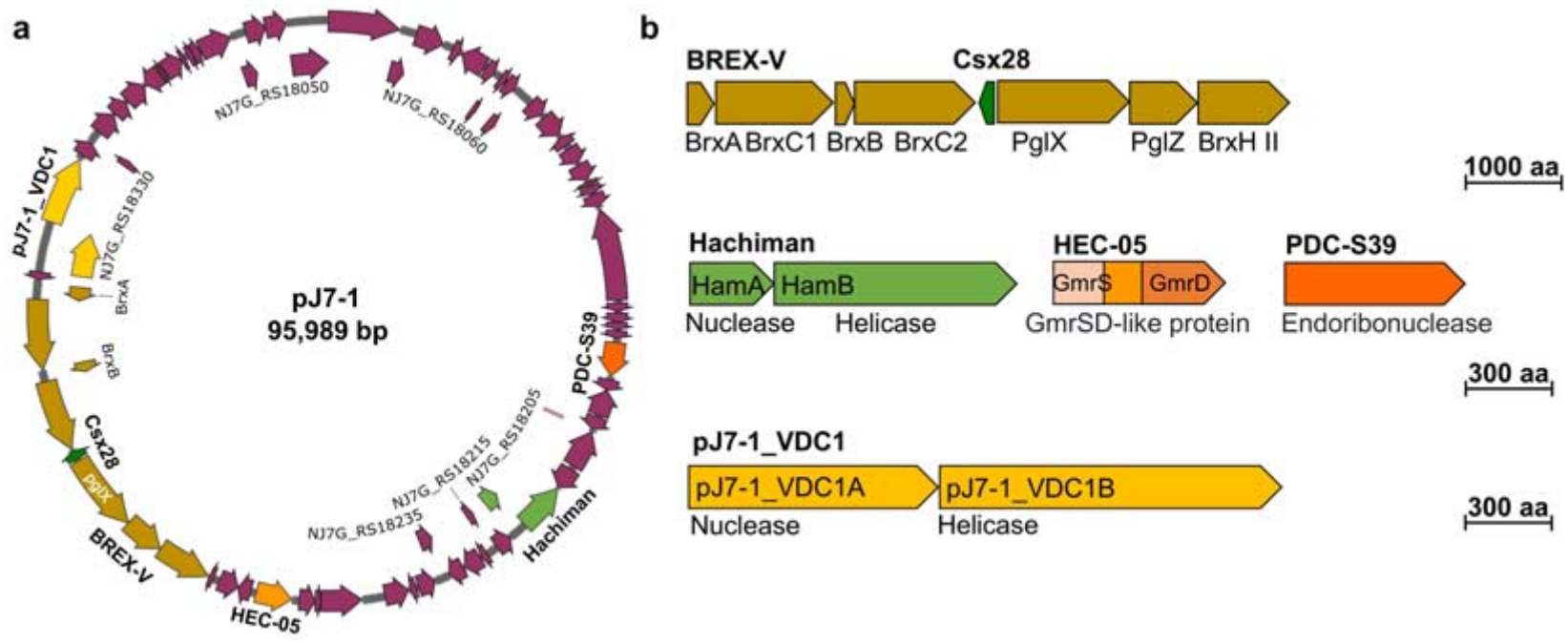
Diverse defense systems are encoded by the large plasmid pJ7-1. **a**, A genetic map of pJ7-1 showing the locations of six predicted antiviral defense systems. The defense systems were differently colored and labeled as indicated. Collectively, they span approximately one-third (∼33 kb) of pJ7-1 (∼96 kb). **b**, Gene organization of the six predicted defense systems. The predicted domains of the corresponding proteins are indicated below.

The HEC-05 (HEC: Hma Embedded Candidate; NCBI gene ID: 13353412) and PDC-S39 (PDC: Phage Defense Candidate; NCBI gene ID: 32220230) are both single-gene defense systems^41,44^ (Fig 2a and Fig 2b). HEC-05, initially identified within Hma defense loci and experimentally characterized in *E. coli*^44^, is a GmrSD-like antiphage defense system in which a single protein contains both GmrS-like and GmrD-like domains^45^ (Fig. 2a, Fig. 2b and Table S2). GmrS and GmrD-like proteins are involved in the recognition and degradation of modified cytosine-containing DNA, particularly DNA containing glycosylated 5-hydroxymethylcytosine (glc-5hmC), such as the DNA of T-even phages^46^. PDC-S39 is a potential defense factor identified based on the principle of “guilt by association”^44^. It contains an endoribonuclease domain associated with CRISPR-Cas systems (Table S2), but its antiviral function has not yet been confirmed in bacteria.

To check if there are additional putative defense systems in pJ7-1 that were not retrieved by PADLOC-DB v2.0.0, we analyzed the sequences adjacent to the identified putative defense systems manually. This analysis led to the identification of two additional putative defense systems (Table S2). One of these is embedded within the BREX coding region (Fig. 2a and Fig. 2b) and encodes a Csx28 homolog (NCBI gene ID: 13353416), an auxiliary effector of the type VI-B2 CRISPR-Cas system^47^. The other is located downstream of the BREX system and comprises two genes (NCBI gene ID: 13353421 and 13353422), which may encode a nuclease and a helicase, respectively (Fig. 2a, Fig. 2b and Table S2). RT-PCR analysis revealed that the two genes are co-transcribed, suggesting that they form an operon (Fig. S1). This locus may constitute a stand-alone antiviral defense system, which we temporarily designated pJ7-1_VDC1 (pJ7-1-encoded Virus Defense Candidate 1).

Overall, we identified six putative defense systems in pJ7-1. These systems are densely clustered in the plasmid and collectively account for approximately one-third of its total length.

### Archaeal type V BREX system displays antiviral and anti-plasmid activity

To determine whether the putative defense systems in pJ7-1 possess antiviral activity, we first performed functional studies in *N. gari* J7-2. For the five systems with sequence lengths of less than 10 kb, namely, Hachiman, HEC-05, PDC-S39, Csx28 and pJ7-1_VDC1, each was individually cloned into the plasmid pFJ6 and subsequently transformed into CJ7 for antiviral activity assays. For the BREX system, which spans more than 18 kb, we instead evaluated its antiviral activity by deleting the system from plasmid pJ7-1. None of the five systems expressed in-trans from pFJ6 conferred resistance to SNJ1 infection (Fig. S2a). However, the susceptibility of the BREX-knockout strain to SNJ1 was approximately 10-fold higher than that of the strain containing the intact BREX system in pJ7-1 (Fig. 3a and Fig. S2b), indicating that the resistance to SNJ1 is mainly mediated by the BREX system. Deletion of *csx28*, which is embedded within the BREX system locus, did not affect the antiviral activity of pJ7-1 (Fig. 3a), suggesting that Csx28 is not required for the BREX-mediated defense.

**Fig 3.**
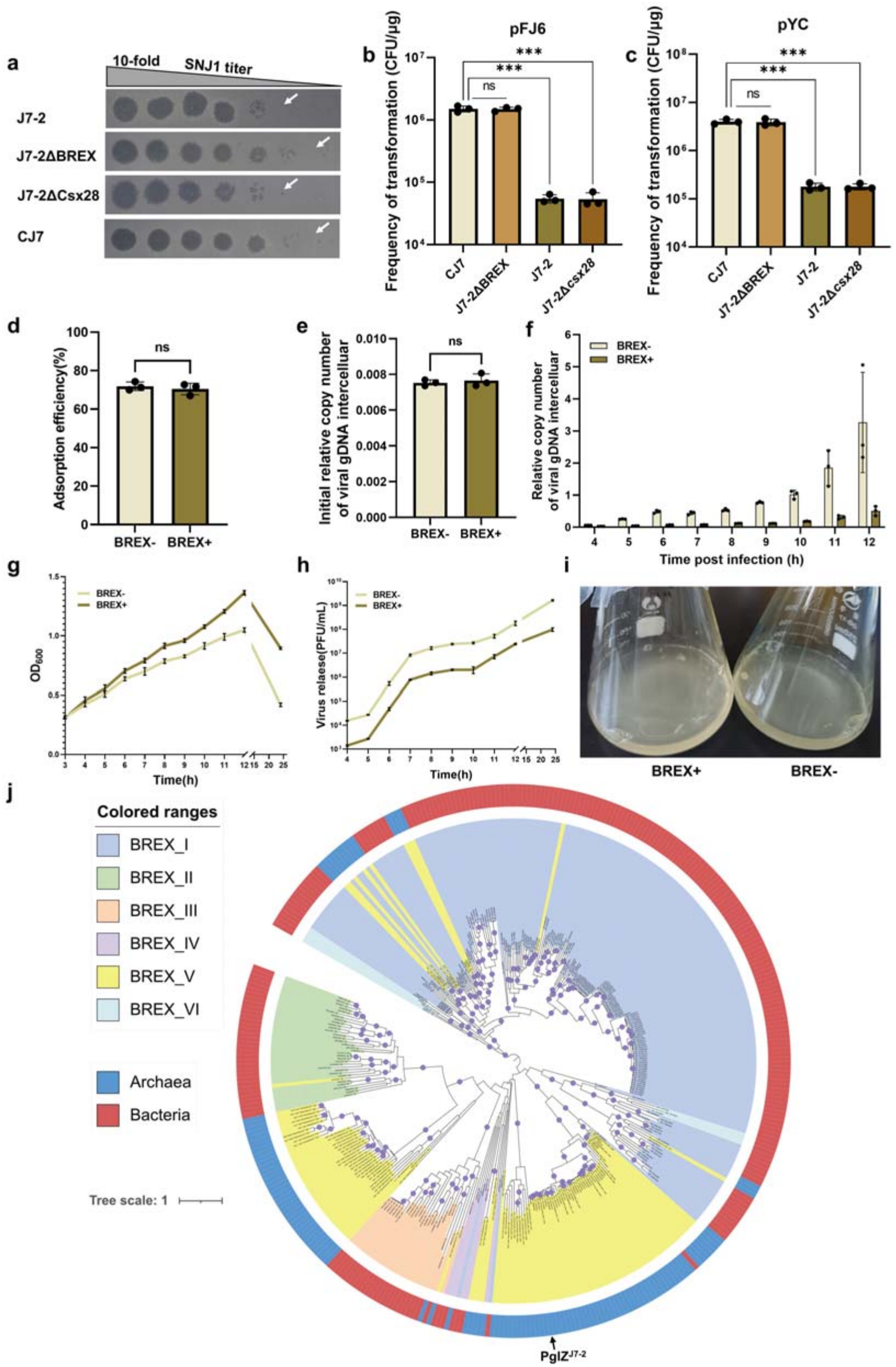
Characterization and phylogenetic analysis of the archaeal type V BREX system. **a**, Plaque assays of the antiviral activity of the BREX system or Csx28 against SNJ1 infection. J7-2 and CJ7 serve as the positive and negative controls, respectively. A representative image from three independent biological replicates is shown. **b-c**, Effects of BREX or Csx28 on the transformation efficiencies of the shuttle plasmids pFJ6-MCS **b** and pYC-SHS **c**. Data in **b** and **c** were obtained from three independent experiments. Statistical significance was performed using one-way ANOVA, \*\*\**P* < 0.001, ns: no significance (0.05 <*P*). **d**, Effect of the BREX system on SNJ1 adsorption efficiency. The data were obtained as described in the Methods. Statistical significance was performed using unpaired two-tailed *t*-test; ns: no significance. BREX-: J7-2/ΔBREX; BREX+: J7-2. **e-f**, Effect of the BREX system on viral genome injection **e** and replication **f**. After incubation of SNJ1 with the host cells for 3 h (hpi), samples were collected at the indicated time points, and the relative copy number of SNJ1 genome was quantified by qPCR. The data obtained at the first time point (3 hpi) were used as the initial relative copy number of the injected viral genomes. **g**, Growth curves of BREX- and BREX+ cultures infected with SNJ1. After incubation of SNJ1 with host cells for 3 h, OD_600_ was measured at 1-h intervals. **h**, Titers of released SNJ1 progeny viruses from BREX- and BREX+ cultures. Starting at 4 h post infection, samples were collected at 1-h intervals, and the titers of released SNJ1 progeny virus were determined using the double-layer agar plate method. **i**, Representative images of BREX- and BREX+ cultures at 24 h post infection. The multiplicity of infection (MOI) was 0.1 in all experiments shown in **d-i**. Data are presented as the mean ± standard deviation of three independent biological replicates. **j**, Maximum-likelihood phylogenetic tree of representative PglZ homologs identified from BREX systems. The phylogenetic tree was reconstructed using IQ-TREE 2 with the best-fit substitution model selected by ModelFinder (BIC criterion). Branch support was assessed using 1000 ultrafast bootstrap (UFBoot2) replicates. Nodes with UFBoot support ≥ 95% were considered robustly supported. The colored clade backgrounds indicate the six BREX subtypes (BREX I-VI). The outer annotation ring indicates the taxonomic domain of each sequence, with Archaea shown in blue and Bacteria shown in red. The reference sequence (PglZ^J7–2^) from *N. gari* J7-2 is indicated by an arrow.

Since the BREX system can restrict SNJ1 replication, we next tested whether it could also inhibit SNJ2 replication, another virus of *N*. *gari* J7-2, whose provirus is integrated into the host chromosome and can be induced by mitomycin C (MMC) treatment^34,36^. We quantified the genome copy number of SNJ2 through qPCR after MMC treatment of the J7-2-derived strains. The genome copy number of SNJ2 in the BREX-knockout strain was significantly higher than that in the wild-type strain (Fig. S2c), indicating that the BREX system could also limit SNJ2 replication. Deletion of *csx28* had no effect on SNJ2 replication (Fig. S2c).

To examine whether the BREX system can inhibit plasmid transformation, we transformed two plasmid vectors, pFJ6-MCS and pYC-SHS, into CJ7 and the three J7-2-derived strains differing in the presence or absence of the BREX system and Csx28. The transformation efficiencies of both plasmids in the BREX-knockout strain were significantly higher than those in the wild-type strain, indicating that the BREX system also inhibits plasmid transformation (Fig. 3b-c). Notably, there was no difference in transformation efficiency between BREX-knockout strain and plasmid-lacking strain CJ7, suggesting that the other five putative defense systems do not restrict the replication of pFJ6-MCS and pYC-SHS plasmids. Taken together, these results demonstrate that the archaeal type V BREX system protects against two distinct viruses and plasmid transformation, and that its activity is independent of Csx28.

### Characterization and phylogenetic analysis of the archaeal type V BREX system

BREX systems are currently classified into six types^43^ (BREX I–VI; Fig. S3). Among them, BREX I systems have been demonstrated to confer broad-spectrum anti-phage activity in bacteria^43,48,49^. In contrast, BREX V systems have not yet been reported to exhibit anti-phage activity. Phylogenetic analysis of bacterial and archaeal BREX systems revealed distinct phyletic distribution patterns of the different types (Fig. 3j). BREX I was overwhelmingly dominant, primarily identified in bacteria, particularly within Pseudomonadota, including model species, such as *E. coli*. BREX II systems were highly enriched in Actinomycetota, whereas BREX III were predominantly distributed in Pseudomonadota and Bacillota, and exhibited higher host diversity. BREX IV and BREX VI were relatively rare, with BREX IV detected in Bacteroidota and BREX VI in Bacillota and Myxococcota. By contrast, BREX V was the only type predominantly distributed in archaea and was mainly found in haloarchaea (Fig. 3j). These distribution patterns reveal distinct host preferences among BREX subtypes and suggest lineage-specific adaptation of BREX systems to bacterial and archaeal hosts.

The pJ7-1 type V BREX system consists of 7 genes encoding DNA-binding protein BrxA, two ORC/Cdc6 homologs (BrxC1 and BrxC2), the conserved BREX component BrxB of unknown function, DNA methyltransferase PglX, the putative metal-dependent nuclease PglZ, and the predicted helicase BrxH II^43,48,50^ (Fig. S4a). To gain additional insight into this system, we assessed its operonic organization. Co-transcriptional analysis showed that the 7 genes form two operons, with *brxA-brxC1-brxB-brxC2* being transcribed as a single transcript, and *pglX-pglZ-brxH II* forming the second operon (Fig. S4a-b). To determine whether both operons are required for BREX-mediated defense against SNJ1, we cloned the first operon into the plasmid pFJ6 and the second operon into the plasmid pSNJ2, each under the control of its native promoter, and performed complementation test in the BREX-knockout strain. As shown in Fig. S4c, neither operon alone displayed antiviral activity against SNJ1 infection, whereas antiviral activity was restored when both operons were simultaneously present, indicating that both operons are required for antiviral defense under native expression conditions. Moreover, individual deletion of any component of the BREX system, except *brxA*, abolished antiviral activity against SNJ1 infection (Fig. S5).

To investigate the antiviral mechanism of the archaeal type V BREX system, we examined its effects on the replication cycle of SNJ1 by co-culturing SNJ1 with BREX-encoding and BREX-deficient strains, respectively. The results showed that the BREX system did not affect viral adsorption (Fig. 3d) or genome injection (Fig. 3e), but it significantly inhibited viral genome replication (Fig. 3f). Moreover, by monitoring the OD_600_ of strains and quantifying viral titers, we found that the BREX system conferred partial protection to the cell population while allowing the release of a limited number of progeny virions during infection (Fig. 3g-i). Taken together, these results indicate that the type V BREX system encoded in pJ7-1 confers modest antiviral protection without completely eliminating the virus.

### Archaeal Hachiman system exhibits broad-spectrum antiviral activity in *H. hispanica*

Many defense systems are known to be virus specific. Although five of the six putative defense systems of pJ7-1 did not exhibit antiviral activity against SNJ1 in *N. gari* J7-2, they may confer protection against other viruses. To assess a larger repertoire of viruses, we used *H. hispanica* ATCC 33960 as a model species, for which multiple viruses suitable for infection assays are available from the research community^32^. Furthermore, we recently had also isolated five viruses infecting *H. hispanica* ATCC 33960 from salt-lakes in western China, including two icosahedral viruses (His3 and NCK7v), two pleomorphic enveloped viruses (HAPV2 and HAPV3), and N6C7 which likely represents a new virus family. We individually cloned each of the putative defense systems encoded by pJ7-1 into the plasmid pWL102 and introduced the resulting constructs into *H. hispanica* ATCC 33960 for antiviral activity assays. Strikingly, the Hachiman system, but not any of the other four systems, conferred strong resistance to most of the viruses tested, including His3, HHPV3, HAPV2, HAPV3, N6C7 and NCK7v (Fig. 4a-g and Fig. S6), indicating that it possesses a broad-spectrum antiviral activity. Expression of either HamA or HamB individually in *H. hispanica* ATCC 33960 did not block the His3 infection, suggesting that both proteins are required for antiviral defense (Fig. S7). Overall, these results suggest that the archaeal Hachiman system has broad-spectrum antiviral activity and both components are necessary, similar to its bacterial counterparts^42^.

**Fig. 4.**
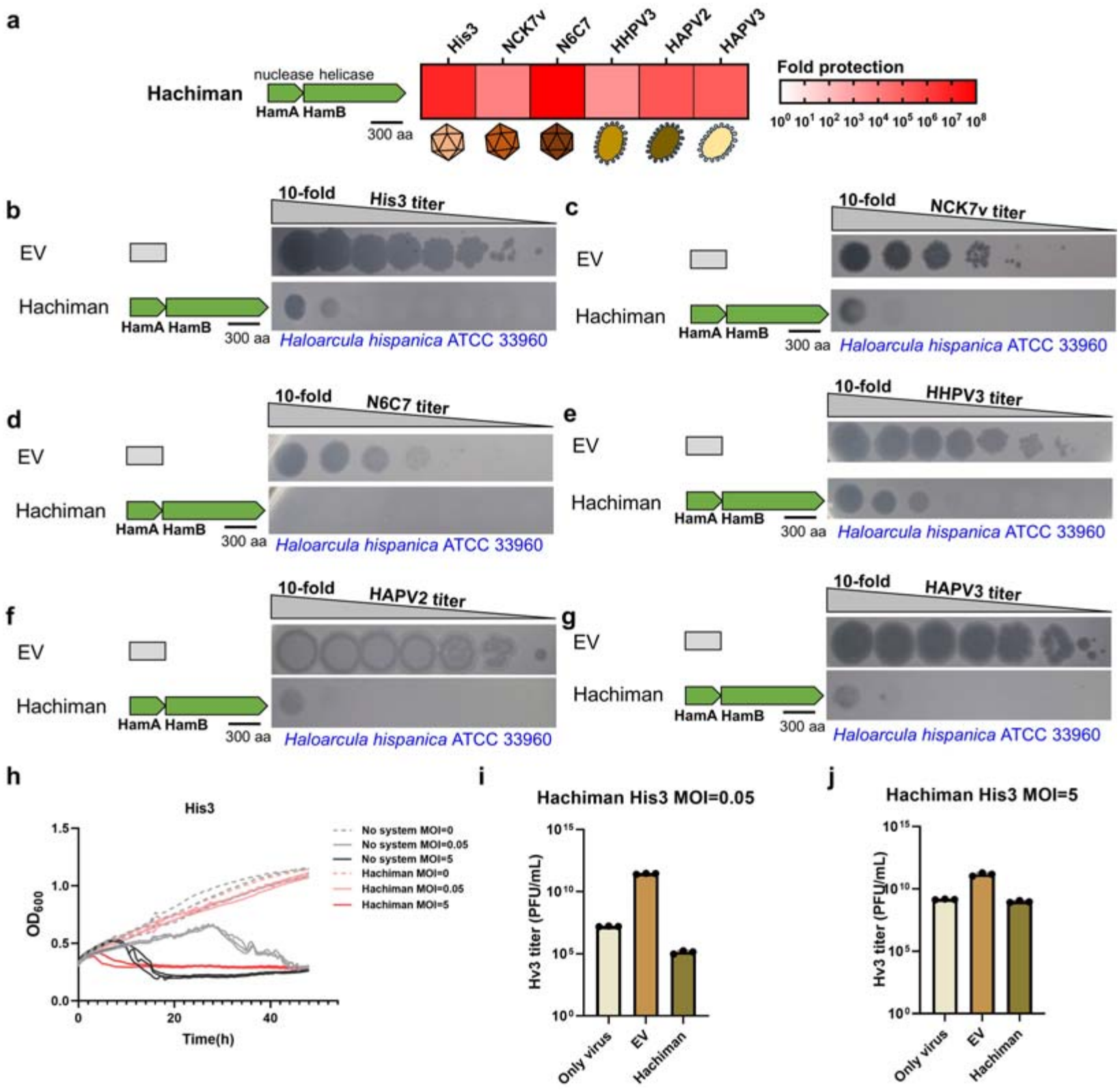
Broad-spectrum antiviral activity of the archaeal Hachiman system in *H. hispanica 33960*. **a**, Fold protection conferred by the haloarchaeal Hachiman system against the indicated archaeal viruses, as determined by serial dilution plaque assays. Comparison was made between a strain expressing the Hachiman system and the control strain carrying the empty vector. Data represent mean of three independent biological replicates. Left: gene organization of the Hachiman system, with the identified protein domains. Scale bar, 300 amino acids. **b-g**, Antiviral activity of the haloarchaeal Hachiman system in *H. hispanica* ATCC 33960 against His3 (**b**), NCK7v (**c**), N6C7 (**d**), HHPV3 (**e**), HAPV2(**f**), and HAPV3 (**g**). Serial dilutions of the indicated archaeal viruses were spotted onto double-layer agar plates containing strains carrying either the Hachiman system or the empty vector. Representative images from three independent biological replicates are shown. The expression vector used in these experiments was the plasmid pWL102. Six archaeal viruses were tested: His3, N6C7, NCK7v, HAPV2, HAPV3, and HHPV3. His3, N6C7, and NCK7v are icosahedral viruses, whereas HAPV2, HAPV3, and HHPV3 are pleomorphic viruses, belonging to Betapleolipovirus. **h**, Growth curves of *H. hispanica* ATCC 33960 cells carrying the haloarchaeal Hachiman system or the empty-vector (no system) following infection with His3 at multiplicities of infection (MOIs) of 0, 0.05, or 5. Three biological replicates are presented for each experiment as individual curves. **i-j**, Final viral titers of cultures infected with His3 at an MOI=0.05 **(i)** or MOI=5 **(j)**. Cultures were collected at 48 h post infection, and then viral titers were quantified by plaque assay using serial dilution samples and expressed as plaque-forming units per millilitre (PFU/mL). The data in **(i)** and **(j)** are presented as the mean ± standard deviation of three biological replicates.

To investigate how the archaeal Hachiman system defends against viral invasion, we infected *H. hispanica* ATCC 33960 cells expressing the system with His3 virus at different MOIs (multiplicities of infection) and monitored cell growth by measuring OD_600_. At an MOI of 0.05, cell growth was not noticeably affected in the presence of the Hachiman system but was significantly reduced in its absence. In contrast, at an MOI of 5, cell growth was strongly impaired regardless of the presence or absence of the Hachiman system (Fig. 4h). Quantification of the released His3 progeny by plaque assay showed that the viral titer was markedly reduced in the presence of the Hachiman system regardless of the MOI (Fig. 4i-j). These results indicate that the archaeal Hachiman system likely mediates antiviral defense through abortive infection, similar to the bacterial systems^42^. However, how the archaeal Hachiman system senses viral infection and induces host cell death requires further investigations.

### Hachiman systems can be divided into two subtypes

Hachiman systems (named after a Japanese guardian deity) typically comprise two components, HamA and HamB^5,42^. Notably, the HamB protein of halophilic archaea is considerably shorter than that of *E. coli*^42^, whereas HamA shows no obvious differences (Fig. 5a and Fig. S8). Structural alignment revealed that the haloarchaeal HamB protein lacks at least one OB (oligonucleotide/oligosaccharide-binding) domain compared with the HamB protein of *E. coli*^42^(Fig. 5b). Further phylogenetic analysis of prokaryotic HamB proteins showed that they can be divided into two main groups: long HamB and short HamB (Fig. 5c). As a result, Hachiman systems may be classified into long and short types based on the domain composition of HamB proteins. The short Hachiman systems are predominantly distributed in Haloarchaea and Bacteroidota, whereas long Hachiman systems are mainly found in Pseudomonadota and Actinomycetota. Additionally, short HamB proteins are distributed across diverse archaeal lineages (Fig. S9). Taken together, these analyses suggest that Hachiman systems have followed distinct evolutionary trajectories in different prokaryotic lineages, and that the two types of the Hachiman systems may display mechanistic differences.

**Fig. 5.**
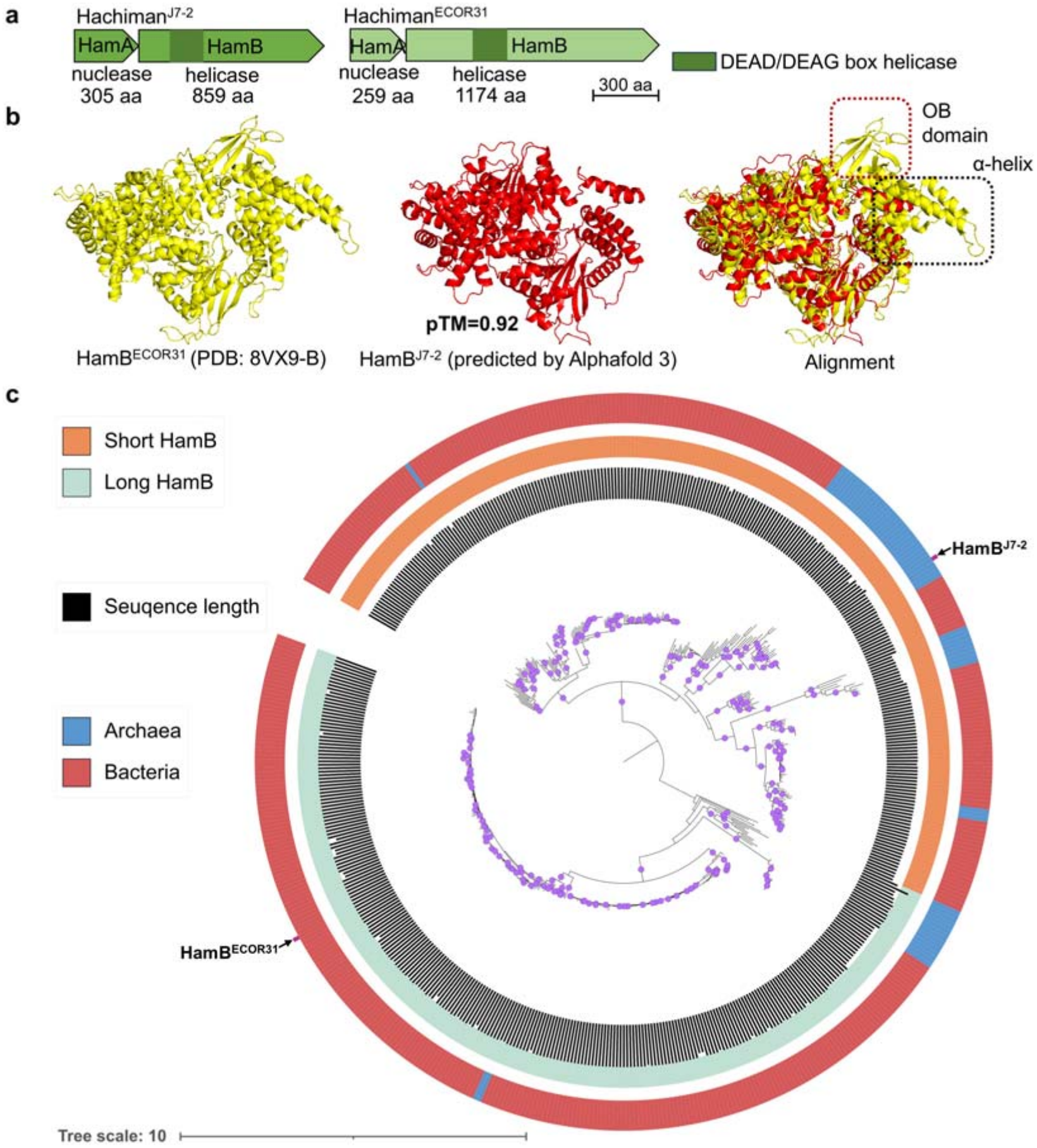
Phylogenetic analysis of prokaryotic HamB proteins. **a**, Gene organization of the Hachiman system of *N. gari* J7-2 (left) and *E. coli* ECOR31 (right). Scale bar, 300 amino acids. **b**, Structural comparison of different HamB proteins. Left: structure of the HamB protein from *E. coli* ECOR31 (PDB: 8VX9-B, long Hachiman). Center: structure model of the HamB protein from *N. gari* J7-2 predicted using Alphafold3 (short Hachiman). Right: structural alignment of the two HamB proteins performed using PyMOL v3.1.5. **c**, Maximum-likelihood phylogenetic tree of representative HamB homologs. The phylogenetic tree was reconstructed using IQ-TREE 2 with the best-fit substitution model selected by ModelFinder (BIC criterion). Branch support was assessed using 1000 ultrafast bootstrap (UFBoot2) replicates. Nodes with UFBoot support ≥ 95% were considered robustly supported. The outer annotation rings indicate the taxonomic domain of each sequence, with Archaea shown in blue and Bacteria shown in red, with short HamB shown in orange and long HamB shown in light green. The tree illustrates the distribution and evolutionary relationships of short and long HamB homologs across archaeal and bacterial lineages.

### Large plasmids of haloarchaea are a treasure trove of defense systems

Given that plasmid pJ7-1 of *N. gari* J7-2 harbors diverse defense systems, we wondered whether the same may be true for other large archaeal plasmids. To address this question, we retrieved all complete archaeal genome sequences from NCBI^51^ and after removing strain-level duplications, retained a final non-redundant dataset of 895 genomes comprising 282 haloarchaea and 613 non-haloarchaea (Table S3).

Interestingly, plasmids are highly prevalent in haloarchaea, but less than 10% of the non-haloarchaea contain plasmids (Fig. S10a). More than 80% of haloarchaeal strains harbored at least one plasmid (Fig. S10a), with some strains carrying up to eight plasmids (Fig. 6a). We next classified archaeal plasmids into two categories based on their size: small plasmids (≤10 kb in length) and large plasmids (>10 kb in length). Among large plasmids, those exceeding 100 kb in length were further designated as megaplasmids. Notably, both absolute numbers and relative proportions of large plasmids were substantially higher in haloarchaea than in other archaea (Fig. 6b and Fig. S10b). On average, each haloarchaeal strain harbors 2.22 plasmids (Fig. S10c), with an average plasmid size of 245 kb (Fig. S10d, Table S4). These results suggest that haloarchaea represent a plasmid-rich group within the domain Archaea and are particularly enriched in large plasmids.

**Fig. 6.**
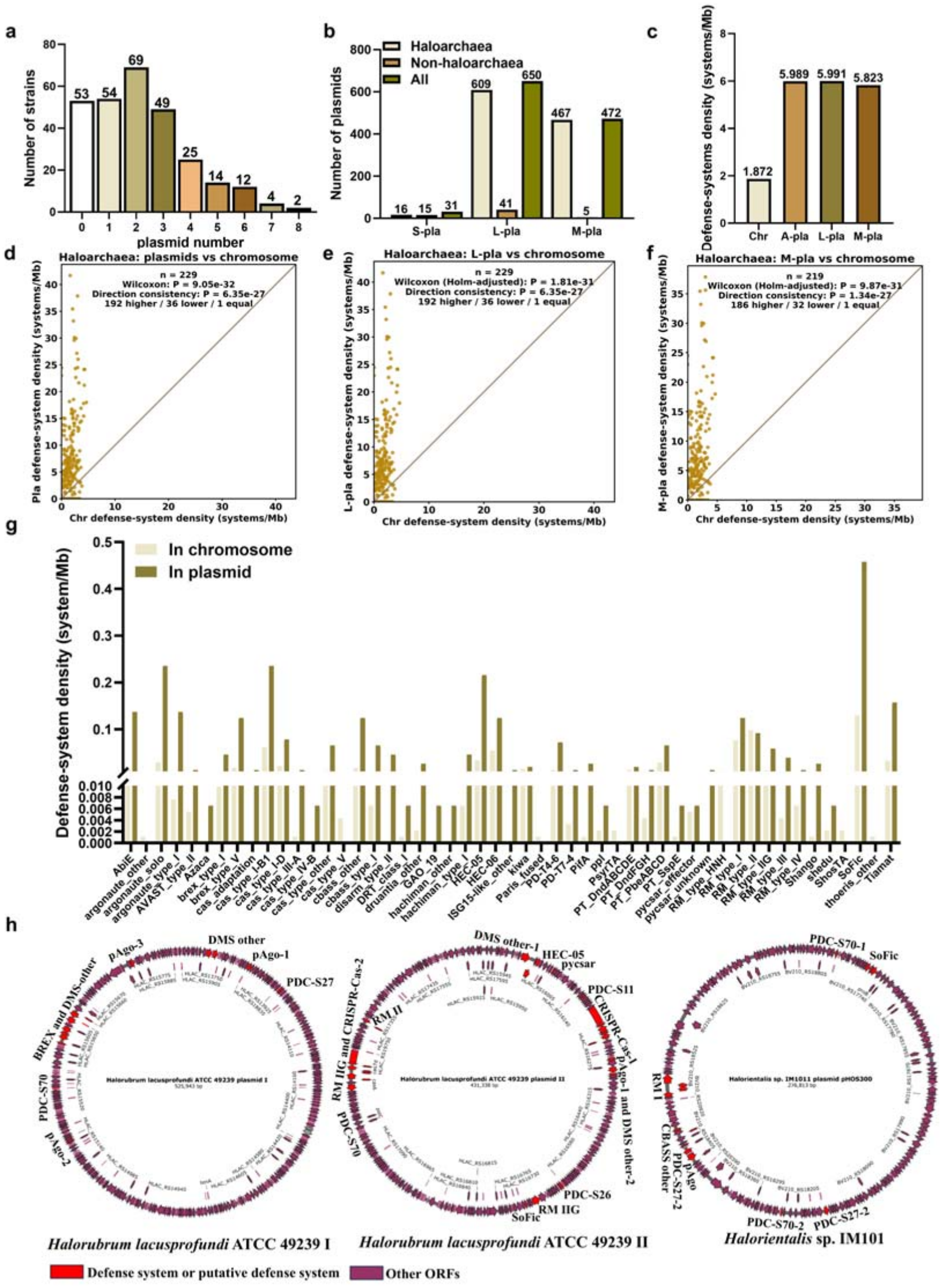
Defense systems are enriched in large plasmids of haloarchaea. **a**, Distribution of plasmid numbers among haloarchaeal genomes. **b**, Numbers of small plasmids (length≤10 kb), large plasmids (10 kb<length), and megaplasmids (100 kb<length) in haloarchaea and non-haloarchaea. Megaplasmids represent a subset of large plasmids and the categories are therefore not mutually exclusive. **c**, Aggregate distribution densities of defense systems in haloarchaeal chromosomes, all plasmids, large plasmids, and megaplasmids. Aggregate densities are descriptive and are expressed as systems per megabase (Mb). **(d–f)** per-genome paired comparisons of defense-system densities between chromosomes and all plasmids (**d**; n=229), large plasmids (**e**; n=229), or megaplasmids (**f**; n = 219). Each point represents one genome; defense-system density in chromosome is plotted on the x-axis and the corresponding plasmid-compartment density on the y-axis. The diagonal line represents x=y; points above the line indicate higher distribution density of defense systems in plasmids. P values shown in each panel were obtained using two-sided paired Wilcoxon signed-rank tests and two-sided binomial sign tests for direction consistency. Wilcoxon P values for large-plasmid and megaplasmid comparisons were Holm-adjusted. Chr: Chromosomes; Pla: plasmids; A-pla: All plasmids; L-pla: Large plasmids; M-pla: megaplasmids. **g**, Densities of individual defense system types in the chromosomes and plasmids of 282 haloarchaeal strains analyzed above. Density is expressed as the number of an individual type of defense system per million base pairs (Mb). Details of the calculation are described in the Methods. **h**, Representative examples of haloarchaeal plasmids harboring diverse defense systems. The left and middle diagrams show two plasmids from *Halorubrum lacusprofundi* ATCC 49239, which together harbor all defense systems identified in this strain. The right diagram shows a plasmid from *Halorientalis* sp. IM101. PDC: Phage Defense Candidate; DMS: DNA-modified system; pAgo: prokaryotic Argonaute.

Defense systems in the chromosomes and plasmids of these 895 archaeal strains were predicted using the PADLOC platform^41^ (see Table S5 for detailed results). A total of 11,255 defense systems were identified in the entire dataset, with 2,635 found in haloarchaea (Table S6). Interestingly, RM systems are broadly present in both haloarchaea and non-haloarchaea (Fig. S11a), whereas CRISPR-Cas systems occur less frequently in haloarchaea than other archaea (Fig. S11b). Notably, no putative defense systems were identified in small plasmids analyzed, implying that they are likely less important for antiviral defense in archaea. We subsequently calculated the defense-system densities in chromosomes, all plasmids, large plasmids and megaplasmids (see Methods). Haloarchaeal plasmids contained 916 defense systems within ∼153 Mb of sequence, corresponding to a distribution density of 5.989 systems per Mb at the aggregate level, approximately 3.2 times that of chromosomes (1.872 systems per Mb), with similarly high densities of 5.991 and 5.823 systems per Mb in large plasmids and megaplasmids, respectively (Fig. 6c, Fig. S12a and Table S6-7). To determine whether this enrichment represents a general trend instead of being driven by a small number of defense-systems-rich plasmids, we performed per-genome paired comparisons of defense-system densities between chromosomes and plasmids. Strikingly, among 229 plasmid-harboring haloarchaeal genomes, plasmid-associated defense-system densities were higher than the corresponding chromosomal densities in 192 genomes. The median density was 6.03 systems per Mb in plasmids and 1.68 systems per Mb in chromosomes (two-sided paired Wilcoxon signed-rank test, P=9.05×10^−32^; direction-consistency test, P=6.35×10^−27^; Fig. 6d, Fig. S13a and Table S8). Accordingly, at the per-genome level, large plasmids (>10 kb) showed a similarly strong enrichment relative to chromosomes (Fig. 6e, Fig. S13b and Table S8, Holm-adjusted P=1.81×10⁻³¹). This pattern remained highly consistent within the megaplasmids subset. Among 219 genomes harboring megaplasmids, defense-system densities were higher in megaplasmids than in corresponding chromosomes in 186 genomes, with median densities of 5.61 and 1.68 systems per Mb, respectively (Holm-adjusted P = 9.87×10⁻³¹; direction-consistency test, P =1.34×10 ²; Fig. 6f, Fig. S13c and Table S8). In contrast, although non-haloarchaeal plasmids showed high defense-systems densities at the aggregate level, per-genome paired analysis did not support a general enrichment relative to chromosomes (Wilcoxon P = 0.131; Fig. S14a-c). Thus, the enrichment of defense systems in plasmids, particularly in large plasmids, is especially widespread and consistent in haloarchaea, implying that plasmids play a predominant role in defense against virus infection or invading foreign DNA.

Lastly, we compared the distribution densities of individual defense system types in haloarchaeal plasmids and chromosomes. The results showed that for most types of defense systems, their distribution densities were higher in plasmids than in chromosomes at the aggregate level (Fig. 6g and Table S9). PDCs were particularly abundant in haloarchaea, especially PDC-S27 and PDC-S70^41,44^ (Fig. S12b), implying that they may play important roles in virus-host interaction across haloarchaea. Interestingly, we found that plasmids from several haloarchaeal strains including *Halorubrum lacusprofundi* ATCC 49239, *Halosimplex aquaticum* XZYJT29, *Halomicrobium urmianum* IBRC-M: 10911, and *Halorientalis* sp. IM101, encode multiple defense systems, similar to pJ7-1 of *N. gari* J7-2 (Fig. 6h and Fig. S15). A representative example is *Halorubrum lacusprofundi* ATCC 49239, which harbors two large plasmids. All 22 defense systems identified in this strain were located on these two plasmids, whereas no defense system was predicted on its chromosome. Together, these findings suggest that large plasmids of haloarchaea serve as a rich reservoir of antiviral defense systems and highlight them as promising sources for the discovery of novel antiviral defense mechanisms.

## Discussion

Exploring archaeal defense systems may not only provide insights into the evolutionary origins of the eukaryotic immunity, but also uncover novel molecular components with potential applications in biotechnology^14^. However, although diverse defense systems have been predicted to be present in many archaeal lineages^6,14^, functional studies thus far have been limited to a few model organisms where genetic tools and suitable viruses are available^52,53^. As a consequence, our understanding of the archaeal defense systems is relatively rudimentary in comparison to the wealth of knowledge available for bacterial and eukaryotic immunity mechanisms. In this study, we serendipitously found that the large plasmid pJ7-1 of the haloarchaeon *N. gari* J7-2 restricts the replication of the simulovirus SNJ1. Subsequently, we found that pJ7-1 harbors six putative defense systems, including type V BREX and Hachiman systems. We validated that both systems exhibit antiviral activities and are distinct from the previously studied bacterial counterparts, suggesting that they may employ different mechanisms for antiviral defense. Importantly, we found that large plasmids of haloarchaea represent rich reservoirs of defense systems, opening new avenues for the identification and detailed characterization of archaeal defense systems.

Since the discovery of BREX systems, their antiviral activity has been well-documented in bacteria, particularly for the type I BREX systems^43,49^. However, archaeal BREX systems have only recently begun to be experimentally characterized. Notably, our phylogenetic analysis has shown that type V BREX systems are largely restricted to archaea and can be considered as an archaea-specific BREX type. A notable feature of this type is the presence of the helicase BrxH II in the second operon^43,50^. We demonstrated that the haloarchaeal type V BREX system displays antiviral activity and further showed that it can inhibit plasmid transformation. Deletion analysis revealed that all components of the type V BREX system, except BrxA, are required for antiviral activity. A recent preprint on a type V BREX system in *H. hispanica* demonstrated methylation-based self–nonself discrimination and identified the virion protein VP1 as an anti-BREX factor^54^. Intriguingly, BrxH II was dispensable for defense for the *H. hispanica* BREX system, unlike the type V BREX system of *N. gari* J7-2^54^, suggesting that the requirement for BrxH II may depend on the infecting virus.

The first operon of the type V BREX system encodes two replication-associated proteins, which are also present in several other BREX subtypes (Fig. S4a). This raises the possibility that type V BREX systems may function at the interface between DNA replication and defense against foreign nucleic acids. Our understanding of the type V BREX systems in haloarchaea remains limited, and many fundamental questions regarding their molecular mechanisms and biological functions have not been resolved. Notably, type V BREX system displays only relatively weak activity against SNJ1 and SNJ2, suggesting that it either recognizes these two viruses poorly or that these viruses have evolved anti-defense factors to neutralize its activity^3,55^, allowing stable co-existence with the host cell. It has been recently shown that haloarchaeal CBASS system also provided a relatively modest (10-fold) protection against the lytic virus HFTV1, and its response to chronic HFPV1 infection was slower and did not cause rapid cell death^24^. Thus, it is possible that the efficiency of archaeal defense systems has been finetuned to limit the toxicity towards the host cells (autoimmunity), at the expense of rapid virus clearance.

Although the archaeal Hachiman system showed no activity in *N. gari* J7-2, it exhibited broad-spectrum antiviral activity in *H. hispanica* ATCC 33960, similar to the Hachiman system of *E. coli*^42^. However, notable differences exist between the Hachiman systems of haloarchaea and that of *E. coli*. We found that the HamB protein of the haloarchaeal Hachiman is substantially shorter than its counterpart in *E. coli*. Structural modeling analysis revealed that the haloarchaeal HamB protein lacks at least one OB domain present in the HamB protein of *E. coli*^42^, suggesting that the former may operate through a mechanism distinct from that of the latter. Based on this structural difference and phylogenetic analysis, we further classified prokaryotic Hachiman systems into two subtypes, long and short Hachiman systems.

The antiviral mechanism of bacterial Hachiman systems has been extensively investigated in *E. coli*, where it functions as a two-component nuclease-helicase complex. According to the current model, HamB senses aberrant DNA structures resulting from DNA damage induced by phage infection, and stimulates ATP hydrolysis, ultimately activating HamA-mediated, nonspecific degradation of both host and phage DNA. This process results in death of the infected cell and the formation of “phantom cells”, thereby restricting viral propagation^42^. Single-stranded DNA-binding proteins and homologous recombination proteins have been reported as potential triggers of bacterial Hachiman activation^56^, whereas the corresponding triggers of the archaeal Hachiman system remain to be identified. Notably, genomes of both SNJ1 and SNJ2 replicate through rolling-circle mechanism^57,58^. Accordingly, differences in infection-associated DNA structures or replication intermediates may partly explain the lack of detectable Hachiman-mediated protection against SNJ1 and SNJ2, although viral or chromosome-encoded inhibitors cannot be excluded. An important direction for future research will therefore be to identify the viral factors that activate archaeal Hachiman systems and determine whether the archaeal Hachiman system mediates antiviral defense by a distinct mechanism from that of the bacterial counterparts.

We also evaluated the antiviral activities of the other four predicted defense systems encoded by pJ7-1 plasmid, namely, PDC-S39, HEC-05, pJ7-1_VDC1 and Csx28. However, none of them restricted the replication of SNJ1 in *N. gari* J7 or any of the tested viruses in *Haloarcula hispanica* ATCC 33960. Nevertheless, these negative results do not exclude potential antiviral functions of these four systems, as their activities may be specific to viruses not included in our assays. Further studies using a broader range of haloarchaeal species and viruses will therefore be required to determine their potential roles in antiviral defense^5,6^.

It has been well recognized that bacterial anti-phage defense systems are prevalent on mobile genetic elements (MGEs)^59^, including integrative conjugative elements (ICEs), integrons, transposons, plasmids, prophages and phage satellites^60–65^. A recent large-scale survey of bacterial and archaeal plasmids revealed that larger plasmids were more likely to carry defense systems^66^. Consistent with these findings, our analysis of 895 archaeal genomes identified large plasmids as major reservoirs of defense systems in haloarchaea. In this group, the aggregate density of defense systems in plasmids was approximately 3.2 times that in chromosomes (Fig. 6c). Paired comparisons revealed higher densities on plasmids than on the corresponding chromosomes in 192 of 229 plasmid-harboring haloarchaeal genomes (Fig. 6d). This enrichment was also statistically significant for large plasmids and the subset of megaplasmids (Fig. 6e, f). Recent eco-evolutionary modeling suggested that MGE-encoded defense systems may be maintained through host-beneficial defense outsourcing or competition among MGEs, depending on the strength of inter-MGE interference^67^. These two scenarios provide plausible evolutionary explanations for the observed enrichment of defense systems in large plasmids of haloarchaea. Notably, two of the putative defense systems we identified manually in pJ7-1 of *N. gari* J7-2 were not predicted by PADLOC, implying that many haloarchaeal plasmids may harbor additional, as-yet-uncharacterized defense systems.

In summary, our study establishes robust experimental platforms for investigating virus-host interactions and antiviral defense in haloarchaea. We show that nearly one third of the large plasmid pJ7-1 is dedicated to encoding diverse defense systems, and demonstrate the antiviral activities of haloarchaeal type V BREX and Hachiman systems. Importantly, our study identifies large plasmids as a major reservoir of defense systems in haloarchaea. These findings expand our understanding of archaeal antiviral immunity and provide a foundation for the discovery and mechanistic characterization of previously unexplored archaeal defense systems.

## Materials and methods

### Strains, culture conditions and transformation methods

All strains used in this study are listed in Table S10. Different strains of *N. gari* J7 and other haloarchaeal strains were cultured in Halo-2 medium or 18% modified growth medium (18% MGM) at 45°C or at the indicated temperatures^37^. Halo-2 medium contained 250 g of NaCl, 30 g of MgCl2·6H2O, 2.5 g of lactalbumin hydrolysate (Difco Laboratories), and 2 g of Bacto yeast extract (Difco Laboratories) per liter of water. Casamino Acids medium (Hv-Ca) or 18% MGM were prepared as described previously^68,69^. Hv-Ca contained 144 g of NaCl, 18 g of MgCl2·6H2O, 21 g of MgSO4·7H2O, 4.2 g of KCl, 5 g of Amicase (Sigma), 0.5 g of CaCl2, and 30 mL of 1 M Tris-HCl (pH 7.5) per liter of water. The 18% MGM contained 144 g of NaCl, 18 g of MgCl2·6H2O, 21 g of MgSO4·7H2O, 4.2 g of KCl, 5 g of peptone (Difco Laboratories), 3 g of Bacto yeast extract (Difco Laboratories), 0.5 g of CaCl2, and 30 mL of 1 M Tris-HCl (pH 7.5) per liter of water. Solid and soft agar plates contained 15 g and 6 g Bacto Agar (BD) per liter, respectively. When required, 5-fluoroorotic acid (5-FOA) was added at a final concentration of 0.25 mg/mL. Pravastatin (Pra) was added to 18% MGM at final concentrations of 5 μg/mL for *H. hispanica* ATCC 33960 and 15 μg/mL for *N. gari* J7. *E. coli* strains were grown at 37°C in Luria-Bertani (LB) medium supplemented with ampicillin (0.1 mg/mL) when required. Transformation of haloarchaea including *N. gari* J7 and *H. hispanica* ATCC 33960, was performed using the modified polyethylene glycol (PEG) method as described previously^70,71^. *E. coli* DH5α and JM110 were transformed using the CaCl_2_ method as described previously^72^.

### Strain construction

Deletion strains lacking individual components of the type V BREX system in *N. gari* J7-2-F were constructed as described previously^37,73^. Briefly, gene-deletion plasmids pNBK-del-BrxX/PglN/Csx28 (X=A, C1, B, C2 or H II; N=X or Z), containing the upstream and downstream flanking sequences of the corresponding target genes, were transformed into J7-2-F. Transformants resulting from the first allelic exchange were selected on Hv-Ca medium. The transformants were then serially passaged in 18% MGM medium for five times to promote a second homologous recombination event. The resulting cultures were diluted and plated on MGM plates containing 5-FOA (0.25 mg/mL) to select for recombinants. At least three independent colonies for each strain were screened by PCR and verified by sequencing. Clones carrying the desired gene deletions were preserved for subsequent experiments. To avoid potential growth defects associated with uracil auxotrophy, the *pyrF* gene was subsequently introduced into the deletion strains used for downstream experiments.

To construct the strain J7-2*, we first generated J7-2-F/pJ7-1*^pyrF^* by introducing the *pyrF* selectable marker into the plasmid pJ7-1 in J7-2-F. The *pyrF* gene was fused by overlap-extension PCR to upstream and downstream homologous arms derived from the large plasmid pJ7-1, and the resulting purified PCR product was transformed into J7-2-F. After transformant colonies appeared, at least three independent colonies were screened by PCR and verified by sequencing. Following confirmation of the correct recombinant, the strain was cultured until the OD_600_ reached 1.0, and the plasmid pJ7-1*^pyrF^* was extracted using a plasmid extraction kit (Cat. No.: 12123). The purified plasmid pJ7-1*^pyrF^* was subsequently transformed into CJ7-F. At least three independent colonies were again screened by PCR and verified by sequencing. After confirmation, the resulting strain was designated J7-2*.

### Plasmid construction

All plasmids used in this study are listed in Supplementary Table S11. The plasmids constructed in this study were divided into two categories according to their functions. The construction procedures are described below, and the primers are listed in Supplementary Table 12.

#### (A) Plasmids for homologous and heterologous expression

To construct plasmids pFJ6-X (X=Hachiman, Csx28, HEC-05, PDC-S39, or pJ7-1_VDC1) carrying different putative defense systems from pJ7-1, DNA fragments containing the indicated defense systems were amplified by PCR from the genomic DNA of *N. gari* J7-2 using the primer pairs pFJ6-Hachiman-F/R, pFJ6-Csx28-F/R, pFJ6-HEC05-F/R, pFJ6-PDC-S39-F/R, and pFJ6-pJ7-1_VDC1-F/R, respectively. The PCR products containing terminal homologous regions were assembled into the MunI-SphI digested pFJ6-MCS vector^30^ using 2×MultiF Seamless Assembly Mix (ABclonal, Cat. No.: RK21020).

To construct plasmids pWL102-X (X=Hachiman, HamA, HamB, Csx28, HEC-05, PDC-S39, or pJ7-1_VDC1) carrying different putative defense systems or components from pJ7-1, the corresponding DNA fragments were amplified by PCR from the genomic DNA of *N. gari* J7-2. The primer pairs used were pWL102-Hachiman-F/R for Hachiman; pWL102-Hachiman-F/pWL102-HamA-R and pWL102-HamA-F/pWL102-Hachiman-R for HamA; pWL102-Hachiman-F/pWL102-HamB-R and pWL102-HamB-F/pWL102-Hachiman-R for HamB; and pWL102-Csx28-F/R, pWL102-HEC05-F/R, pWL102-PDC-S39-F/R, and pWL102-pJ7-1_VDC1-F/R for Csx28, HEC-05, PDC-S39, and pJ7-1_VDC1, respectively. The PCR products containing terminal homologous regions were assembled into the BamHI-KpnI digested pWL102-MCS vector^74^ using 2× MultiF Seamless Assembly Mix (ABclonal, Cat. No.: RK21020).

#### (B) Plasmids for homologous recombination-mediated gene deletion

Plasmids pNBK-del-BrxX/PglN/Csx28 (X = A, C1, B, C2 or H II; N = X or Z), used to construct the corresponding ΔBrxX/PglN/Csx28 deletion strains, contain the upstream and downstream flanking sequences of the respective target genes. The upstream and downstream homologous arms were amplified from the genomic DNA of *N. gari* J7-2 by PCR using the primer pairs BrxX/PglN/Csx28-F1/R1 and BrxX/PglN/Csx28-F2/R2, respectively. The resulting PCR products containing terminal homologous regions were assembled into the HindIII-AflII digested pNBK-F vector^73^ using 2× MultiF Seamless Assembly Mix (ABclonal, Cat. No.: RK21020).

### Propagation of archaeal viruses

SNJ1 infects CJ7^33,35^, which does not contain plasmid pJ7-1, most efficiently and was therefore propagated in this strain. Briefly, CJ7 cells were cultured to the early exponential phase (OD_600_ =0.3-0.5) and then infected with SNJ1 at an MOI of 10. After incubation at 45°C with shaking for 24 h, the culture was centrifuged at 10,000 rpm for 10 min. The supernatant was collected and centrifuged again under the same conditions, followed by filtration through a 0.22 μm filter. The resulting cell-free supernatant was used as the SNJ1 virus stock.

His3, HHPV3^32^, HAPV2, and HAPV3 most efficiently infect *H. hispanica* ATCC 33960 and were therefore propagated using this strain. N6C7 and NCK7v were propagated in their most susceptible hosts, *Halorubrum* sp. N6 and *Halorubrum* sp. NCK7, respectively. For virus propagation, the corresponding host cells (*H. hispanica* ATCC 33960, *Halorubrum* sp. N6, or *Halorubrum* sp. NCK7) were cultured to the early exponential phase and then infected with the respective virus (His3, HHPV3, HAPV2, HAPV3, N6C7, or NCK7v) at an MOI of 10. The infected cultures were incubated at 45°C with shaking for 48 h and then centrifuged at 10,000 rpm for 10 min. The supernatants were collected and centrifuged again under the same conditions to remove residual cell debris, followed by filtration through a 0.22 μm filter. The resulting cell-free supernatants were used as virus stocks. The titers of all virus stocks were determined by double-layer plaque assay as described below.

### Double-layer plaque assay: virus titration and virus infection

#### (A) Double-layer spreading assay

Viral titers were determined as plaque-forming units per milliliter (PFU/mL) using a double-layer spreading assay as described previously, with minor modifications^37^. For SNJ1, 100 μL of serial 10-fold dilutions of the virus stock and 400 μL of a late-exponential-phase CJ7 culture (OD_600_=0.8-1.0) were mixed with 4 mL of molten Halo-2 soft agar medium (top layer) and immediately poured onto Halo-2 solid agar medium (bottom layer). The plates were incubated at 37°C for 48 h, after which plaques were counted. For His3, HHPV3, HAPV2, and HAPV3, 100 μL of serial 10-fold dilutions of each virus stock and 400 μL of a *H. hispanica* ATCC 33960 culture were mixed with 4 mL of molten 18% MGM soft agar medium and immediately poured onto 18% MGM solid agar medium. The plates were incubated at 37°C for 72 h before plaque enumeration. For N6C7 and NCK7v, double-layer spreading assays were performed using either their respective most susceptible hosts, *Halorubrum* sp. N6 and *Halorubrum* sp. NCK7, or *H. hispanica* ATCC 33960, following the same procedure described above in 18% MGM medium. The plates were incubated at 37°C for 72 h before plaques were counted.

#### (B) Double-layer spot assay

For plaque assays used to evaluate the antiviral activity of predicted defense systems against SNJ1, 400 μL of a late-exponential-phase CJ7 culture (OD_600_=0.8-1.0) carrying either an empty vector or a predicted defense system, or a J7-2-derived culture lacking the type V BREX system or an individual component within the BREX region, was mixed with 4 mL of molten Halo-2 soft agar medium and immediately poured onto Halo-2 solid agar medium. After solidification, 2 μL of serial 10-fold dilutions of the virus stock were spotted onto the surface of the agar. The plates were incubated at 37°C for 48 h. For the six archaeal viruses His3, HHPV3, HAPV2, HAPV3, N6C7, and NCK7v, 400 μL of a late-exponential-phase *H. hispanica* ATCC 33960 culture (OD_600_=0.8-1.0) carrying either an empty vector or a predicted defense system was mixed with 4 mL of molten 18% MGM soft agar medium containing pravastatin (5 μg/mL) and immediately poured onto solid 18% MGM medium containing pravastatin (5 μg/mL). After solidification, 4 μL of serial 10-fold dilutions of the corresponding virus stock were spotted onto the surface of agar. The plates were incubated at 37°C for 72 h. Plaque formation was documented by photography.

### Prediction and analysis of defense systems encoded by the large plasmid pJ7-1

To predict defense systems encoded in the large plasmid pJ7-1, its sequence in GenBank format was submitted to the PADLOC web server (PADLOC-DB v2.0.0, https://padloc.otago.ac.nz/padloc)^41^. For the defense systems predicted by PADLOC, the upstream and downstream genomic regions were further examined to identify potential defense-related genes or previously unrecognized defense systems in their vicinity. Domain architectures of the proteins encoded by each defense system were analyzed using HHpred (https://toolkit.tuebingen.mpg.de/tools/hhpred)^75^. Structures of HamA and HamB proteins were predicted using AlphaFold Server (https://alphafoldserver.com/), powered by AlphaFold 3^76^, and structural alignments of HamA and HamB proteins from different Hachiman systems were performed using PyMOL v3.1.5.

### Phylogenetic analysis

#### Phylogenetic analysis of BREX-associated proteins

Representative BREX-associated protein sequences from the characterized type V BREX system of *N. gari* J7-2 were used as reference sequences for homolog identification. These included core BREX-associated components such as BrxC1, BrxC2, and PglZ. After sequence standardization and removal of redundant or incomplete entries, sequences corresponding to each BREX-associated protein were aligned separately. Poorly aligned and gap-rich regions were trimmed, and the resulting curated alignments were used to construct profile hidden Markov models (HMMs) for the respective BREX-associated proteins.

The BREX-associated HMMs were used to search archaeal and bacterial protein databases to identify candidate BREX-related homologs. Candidate hits were filtered based on HMM score, E-value, sequence length, and sequence completeness. In addition to individual HMM matches, genomic neighborhood information was examined to identify candidate BREX systems. Specifically, hits located on the same contig were assessed to determine whether multiple BREX-associated components were present and whether their relative positions were consistent with a BREX gene organization.

For each candidate BREX system, representative sequences were retained after the removal of redundant and low-confidence hits. The final PglZ sequence dataset was subjected to multiple sequence alignment and trimming, and a maximum-likelihood phylogenetic tree was inferred using IQ-TREE 2 with automatic model selection^77,78^. The resulting tree was annotated with taxonomic affiliation, domain-level classification and BREX subtype to assess the distribution and evolutionary relationships of BREX systems.

### Phylogenetic analysis of HamB homologs in Hachiman systems

Representative HamB protein sequences from the characterized Hachiman systems of *E. coli* ECOR31^42^ and *N. gari* J7-2 were used as reference sequences for homolog identification. Candidate HamB homologs were identified in archaeal and bacterial protein databases using profile hidden Markov model (HMM)-based searches. Candidate hits were filtered based on HMM score, E-value, sequence length, and sequence completeness.

Low-confidence, incomplete, and highly redundant sequences were removed to generate a representative set of HamB homologs for downstream analyses. The final HamB sequence dataset, including HamB from *E. coli* ECOR31 (HamB^ECOR31^) and *N. gari* J7-2 (HamB^J7–2^), was subjected to multiple sequence alignment, followed by trimming to remove poorly aligned and gap-rich regions.

A maximum-likelihood phylogenetic tree was inferred from the trimmed HamB protein alignment using IQ-TREE 2 with automatic model selection^77,78^. The resulting tree was annotated with taxonomic affiliation, domain origin and HamB type to assess the evolutionary distribution of HamB homologs across Hachiman systems.

### Analysis of co-transcription within the Type V BREX and pJ7-1_VDC1 systems

For co-transcription analysis of genes within the Type V BREX and pJ7-1_VDC1 systems, total RNA was extracted from J7-2 using TRIzol reagent (Invitrogen, Cat. No. 15596026CN) as previously described^57^. Residual genomic DNA was removed from the extracted RNA, and the treated RNA was subsequently reverse-transcribed into complementary DNA (cDNA) using the PrimeScript FAST RT reagent Kit with gDNA Eraser (TaKaRa, Cat. No. RR092A) according to the manufacturer’s instructions. The resulting cDNA was used as the template for PCR with specific primers (Table S12) designed to amplify intragenic and intergenic regions within the *brxA*-*brxC1*-*brxB*-*brxC2*, *pglX*-*pglZ*-*brxHII*, and pJ7-1_*vdc1A-B* gene clusters.

### Adsorption and replication assay of virus

The adsorption efficiency of SNJ1 was determined as described previously^37^. To determine the effect of the BREX system on SNJ1 genome replication, SNJ1 was mixed thoroughly with 10 mL of early-exponential-phase cultures (OD_600_=0.3) of the indicated strains (BREX− or BREX+) in Halo-2 medium at a multiplicity of infection (MOI) of 0.1. The cultures were then incubated statically at 45°C for 3 h. After incubation, cells were collected by centrifugation at 3,000 rpm for 5 min and washed twice with equal volume of Halo-2 medium to completely remove uninjected viruses. The cell pellets were then resuspended in the original volume of Halo-2 medium and incubated at 45°C with shaking. Starting at 3 h post infection (hpi), 10 μL of each culture was collected at 1-h intervals until 12 hpi and mixed with 490 μL of distilled water. The resulting samples were used for quantitative PCR (qPCR) analysis to determine the relative copy number of the SNJ1 genome. The host chromosomal *radA* gene was used as the reference gene, whereas *orf14* of SNJ1 was used for detection of viral genome. The primers used for qPCR are listed in Table S12. The reactions were set up as described previously^35^, and amplification was performed according to the manufacturer’s instructions. Relative copy numbers of viral genome were calculated using the 2^−ΔCT^ method^79^. The data obtained at the first time point (3 hpi) were used as the initial relative copy number of the injected viral genomes. Three independent biological replicates were performed, and data are presented as the mean ± standard deviation.

To determine the effect of the BREX system on SNJ2 replication following induction, strains J7-2, J7-2ΔBREX, and J7-2ΔCsx28 were cultured in Halo-2 medium at 45°C for 24 h to the mid-exponential phase (OD_600_=0.6-0.8). The cultures were then treated with mitomycin C (MMC; 1 μg/mL) for 30 min at 37°C with shaking in the dark. Cells were collected by centrifugation at 10,000 rpm for 5 min and washed twice with equal volume of Halo-2 medium to remove residual MMC. The cell pellets were then resuspended in the original volume of Halo-2 medium and incubated at 45°C with shaking for an additional 24 h. After incubation, 10 μL of each culture was mixed with 490 μL of distilled water and used for quantitative PCR (qPCR) analysis to determine the relative copy number of the SNJ2 genome. The experimental procedures and data analysis were performed as described previously^36^. Three independent biological replicates were performed, and data are presented as the mean ± standard deviation.

### Liquid-culture growth assays and estimation of archaeal virus production

For analysis of the BREX system, SNJ1 was thoroughly mixed with 20 mL of early-exponential-phase culture (OD_600_ = 0.3) of each indicated strain (BREX− or BREX+) in Halo-2 medium at an MOI of 0.1. The cultures were then incubated statically at 45°C for 3 h. After incubation, cells were collected by centrifugation at 3,000 rpm for 5 min and washed twice with equal volume of Halo-2 medium. The cell pellets were then resuspended in the original volume of Halo-2 medium and incubated at 45°C with shaking^37^. At 3, 4, 5, 6, 7, 8, 9, 10, 11, 12, and 24 h post infection, 1 mL of each culture was collected for measurement of OD_600_. The samples were subsequently centrifuged at 12,000 rpm for 5 min, and the supernatants were collected and filtered through a 0.22 μm membrane filter. SNJ1 titers in the filtered supernatants were determined using the double-layer spreading assay, except for the initial sample collected at 3 h post infection. Three independent biological replicates were performed, and data are presented as the mean ± standard deviation.

For analysis of the Hachiman system, liquid-culture assays were performed in 18% MGM medium containing pravastatin (5 μg/mL). Strains containing the Hachiman expression plasmid (pWL102-Hachiman) or the empty vector (pWL102-MCS) were cultured overnight at 45°C with shaking at 200 rpm. The following morning, the cultures reached an OD_600_ of approximately 0.3, corresponding to a cell density of approximately 3× 10 CFU/mL. Aliquots of 200 μL of each culture were then dispensed into 100-well microplates. His3 was added to the cultures at the indicated multiplicities of infection (MOIs) of 0, 0.05, or 5 using a virus stock with a titer of 1×10^10^ PFU/mL. The cultures were incubated at 45°C with shaking at 200 rpm for 48 h, with OD_600_ readings every 15 minutes to monitor their growth. To estimate the yield of free progeny viruses at the end of the liquid-culture assays, cells from wells infected at the indicated MOIs were pelleted by centrifugation. The supernatants were collected and filtered through a 0.22 μm membrane filter, and His3 titers in the resulting cell-free supernatants were determined by double-layer spreading assay. All liquid assays were performed in biological triplicate, sourcing strains from independent overnights.

### Systematic analysis of defense systems in archaea with complete genomes Data collection

To construct a high-quality archaeal genome dataset, genome assemblies were retrieved from the NCBI Genome database^51^. Only assemblies designated as “Complete Genome”, totaling 903, were retained, whereas incomplete assemblies at the contig, scaffold, or chromosome level were excluded to ensure high assembly continuity and minimize potential biases associated with fragmented genomes. Genome sequences were downloaded in FASTA format (Genome sequences, file source: All). When both RefSeq and GenBank assemblies were available for the same genome, RefSeq assemblies (GCF accessions) were preferentially selected; otherwise, GenBank assemblies (GCA accessions) were retained. Data retrieval was completed on April 3, 2026.

### Taxonomic annotation

Taxonomic classification was performed using TaxonKit v0.20.0^80^ based on the NCBI Taxonomy database^81^. Taxonomy identifiers (TaxIDs) associated with each genome were used to retrieve complete lineage information using the lineage function. The resulting lineage strings were subsequently reformatted into standardized taxonomic ranks, including superkingdom, phylum, class, order, family, genus, and species, using the reformat function. Missing taxonomic ranks, particularly at the class level, were retained as null values and designated as “Other” in downstream analyses. The numbers of strains and genome sizes were then summarized across different archaeal classes. The local taxonomy database was constructed from the NCBI taxonomy dump (taxdump.tar.gz), including the names.dmp, nodes.dmp, delnodes.dmp, and merged.dmp files. Subsequently, the plasmid profiles of strains from different archaeal classes were analyzed, including plasmid number and size. Plasmids were further categorized according to sequence length as small plasmids (≤10 kb), large plasmids (>10 kb), and megaplasmids (>100 kb); megaplasmids therefore represent a subset of large plasmids.

### Identification of defense systems in archaeal genome dataset

Antiviral defense systems were identified using PADLOC v2.0.0 with default parameters^41^. Predicted defense systems were then mapped to their corresponding genomic locations and classified as chromosome- or plasmid-encoded. Potentially redundant genomes were then identified based on strain designations and defense-system repertoires. Genomes were considered redundant only when they represented the same biological strain and exhibited identical defense-system repertoires, including system type, gene composition, and replicon localization. In such cases, only one representative genome was retained. After strain-level dereplication, a final dataset of 895 non-redundant genomes was retained for subsequent analyses. Additionally, genomes in which no defense systems were detected were retained in the dataset to minimize sampling bias and enable comprehensive comparative analyses.

### Statistical analysis

Firstly, the frequencies of restriction-modification (RM) and CRISPR-Cas systems were calculated. Subsequently, both the numbers and distribution densities of defense systems across different genomic compartments were analyzed. The distribution density of defense systems was calculated as the number of defense systems divided by the total sequence length of the corresponding genomic compartment and expressed as systems per megabase (systems/Mb). Aggregate densities were calculated from pooled sequence lengths and defense-system counts and were used for descriptive comparisons only. Per-genome densities of defense systems were calculated independently for chromosomes, all plasmids, large plasmids, and megaplasmids within each genome, and paired comparisons were performed between chromosomes and the corresponding plasmids. For statistical analysis of per-genome level, only genomes containing the relevant plasmid class were included in paired comparisons. Because per-genome densities of defense systems were strongly skewed and contained zero and extreme values, chromosome-plasmid comparisons were performed using two-sided paired Wilcoxon signed-rank tests. Two-sided binomial sign tests were additionally used to assess the consistency of the direction of paired differences, excluding equal pairs. The overall plasmid-chromosome comparison was treated as the primary analysis, whereas comparisons involving large plasmids and megaplasmids were treated as secondary analyses and adjusted using the Holm method. Statistical analyses were performed using Python 3.13.5 with NumPy 2.3.5^82^ and SciPy 1.17.0^83^. Figures were generated using Matplotlib 3.10.8^84^ and GraphPad Prism 9.0.0.

Other statistical methods used in this study are described in the corresponding figure legends. Unless otherwise stated, bar graphs represent the mean ± standard deviation of three independent biological replicates.

## Acknowledgements

We thank members of the Chen lab, Du lab, Wu lab and Krupovic lab for advice and helpful discussions to carry out this study. This study was supported by National Natural Science Foundation of China to X.C. (grant 32570185; 92451302) and S.D. (grants 92451302 and 32270167).

