## Supplemental figure for "Large plasmids of haloarchaea are reservoirs for antiviral defense systems"

**Plasmid-encoded Hachiman and type V BREX systems protect halophilic archaea against diverse viruses**

*** To whom correspondence should be addressed:**

Shishen Du

e-mail: ssdu@whu.edu.cn

Xiangdong Chen

e-mail: xdchen@whu.edu.cn

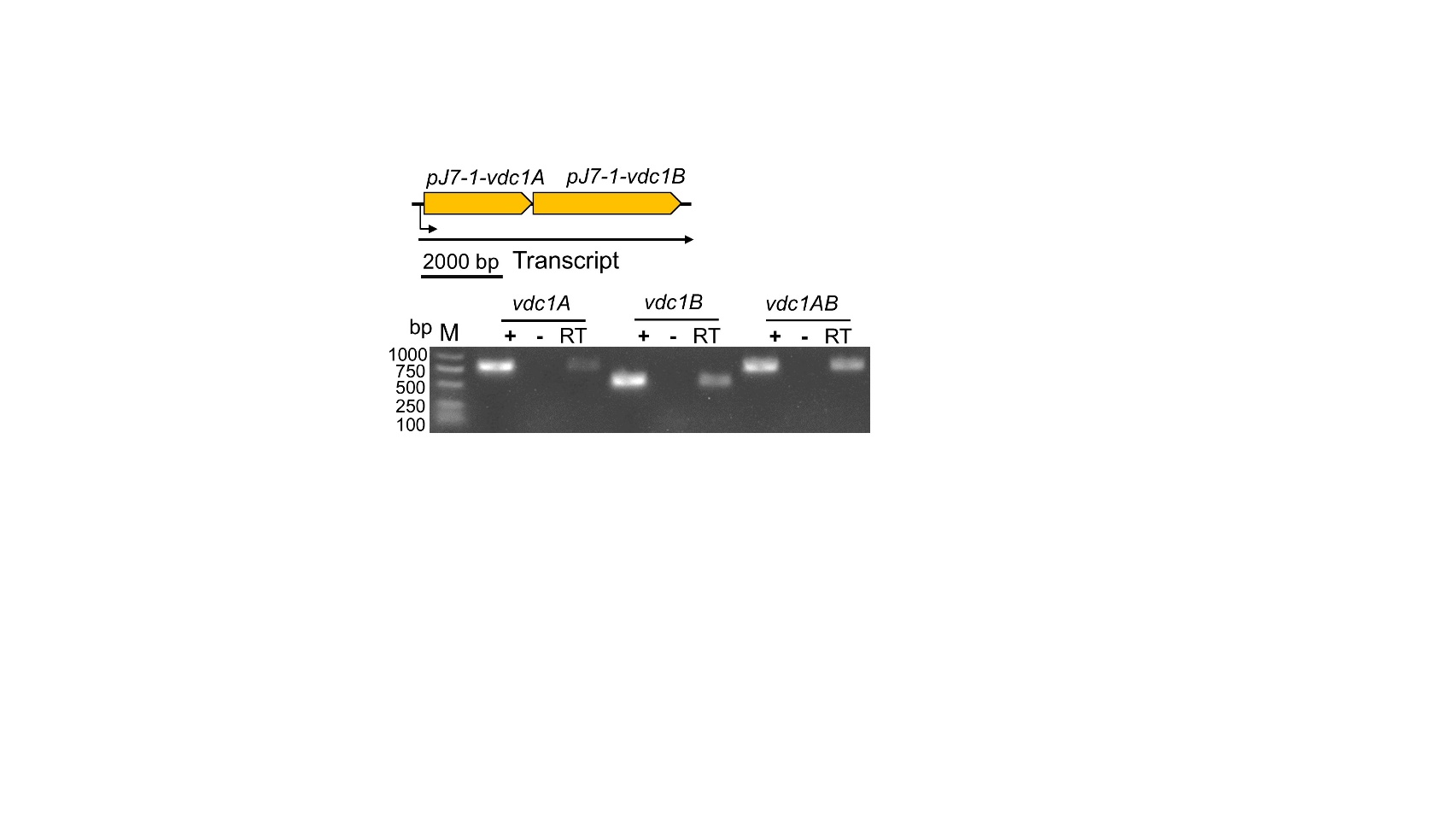

**Fig. S1 The pJ7-1_VDC1 genes form a single operon**

Verification of the operon structure by co-transcription analysis. Top, gene organization of the pJ7-1_VDC1 in N. *gari* J7-2. Bottom, co-transcription analysis of genes within the system. Total RNA from strain J7-2 was reverse transcribed, and the resulting cDNA was analyzed by PCR (RT-PCR) to determine the co-transcription status of adjacent genes. +, genomic DNA used as the template; −, RNA with gDNA removed used as the template; RT, cDNA generated by reverse transcription used as the template.

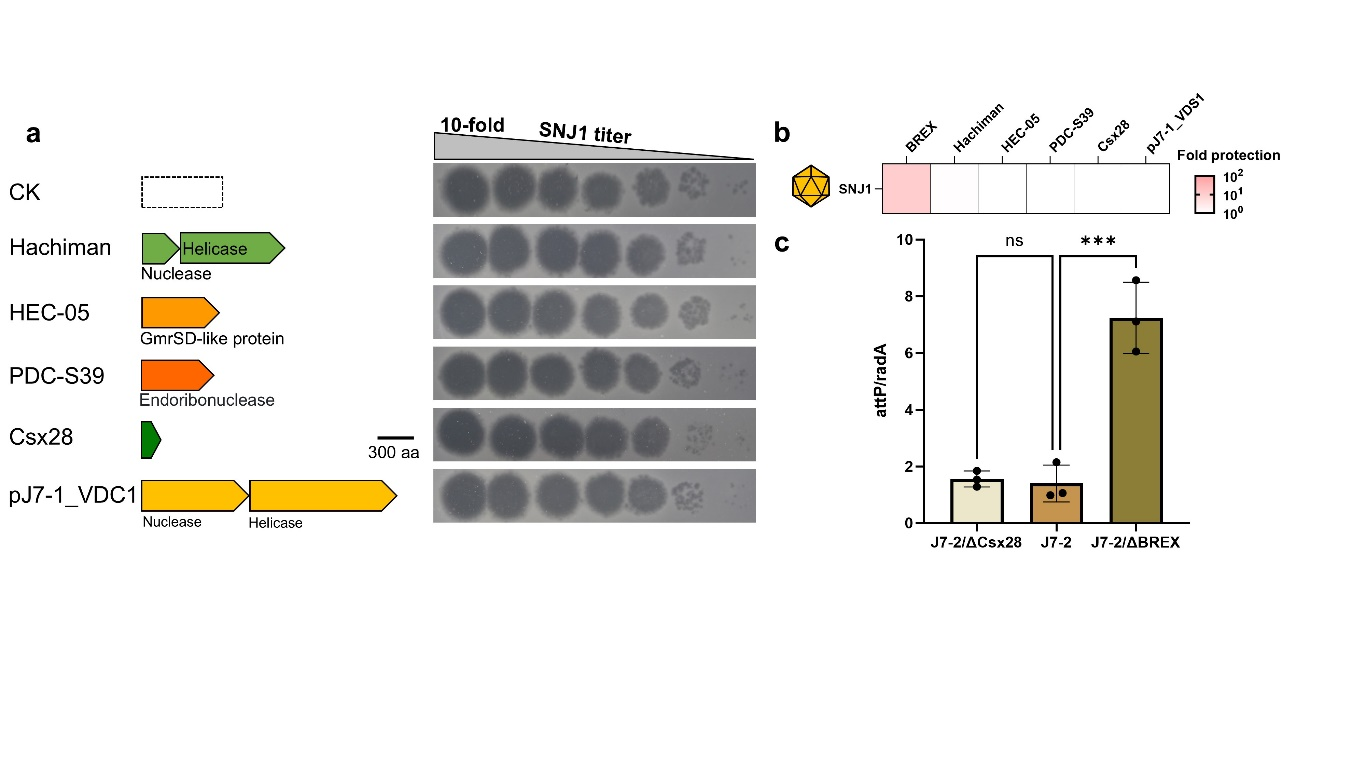

**Fig. S2 Test of antiviral activity of predicted defense systems encoded by pJ7-1.**
**a**, Test of the ability of five predicted defense systems to protect against SNJ1 infection in N. *gari* CJ7 by plaque assay. Serial dilutions of SNJ1 were spotted onto double-layer plates containing strains expressing the indicated predicted defense systems from plasmid pFJ6. The empty-vector pFJ6-MCS served as the negative control. Left, gene organization of the predicted defense systems with identified protein domains. Scale bar, 300 amino acids. Representative images from three independent biological replicates are shown. **b**, Antiviral activities of the six defense systems, presented as fold protection in plating assays relative to the empty-vector pFJ6-MCS. **c**, Effects of the Type V BREX system or Csx28 on SNJ2 replication. Strains J7-2, J7-2ΔBREX, and J7-2ΔCsx28 were treated with mitomycin C (MMC), cultured for 24 h, and subsequently subjected to qPCR analysis to determine the relative copy number of the SNJ2 genome, as indicated by attP. Bars represent the mean ± standard deviation of three independent biological replicates, with individual data points shown. Statistical significance was assessed using one-way ANOVA. ***P < 0.01; ns, not significant (P > 0.05).

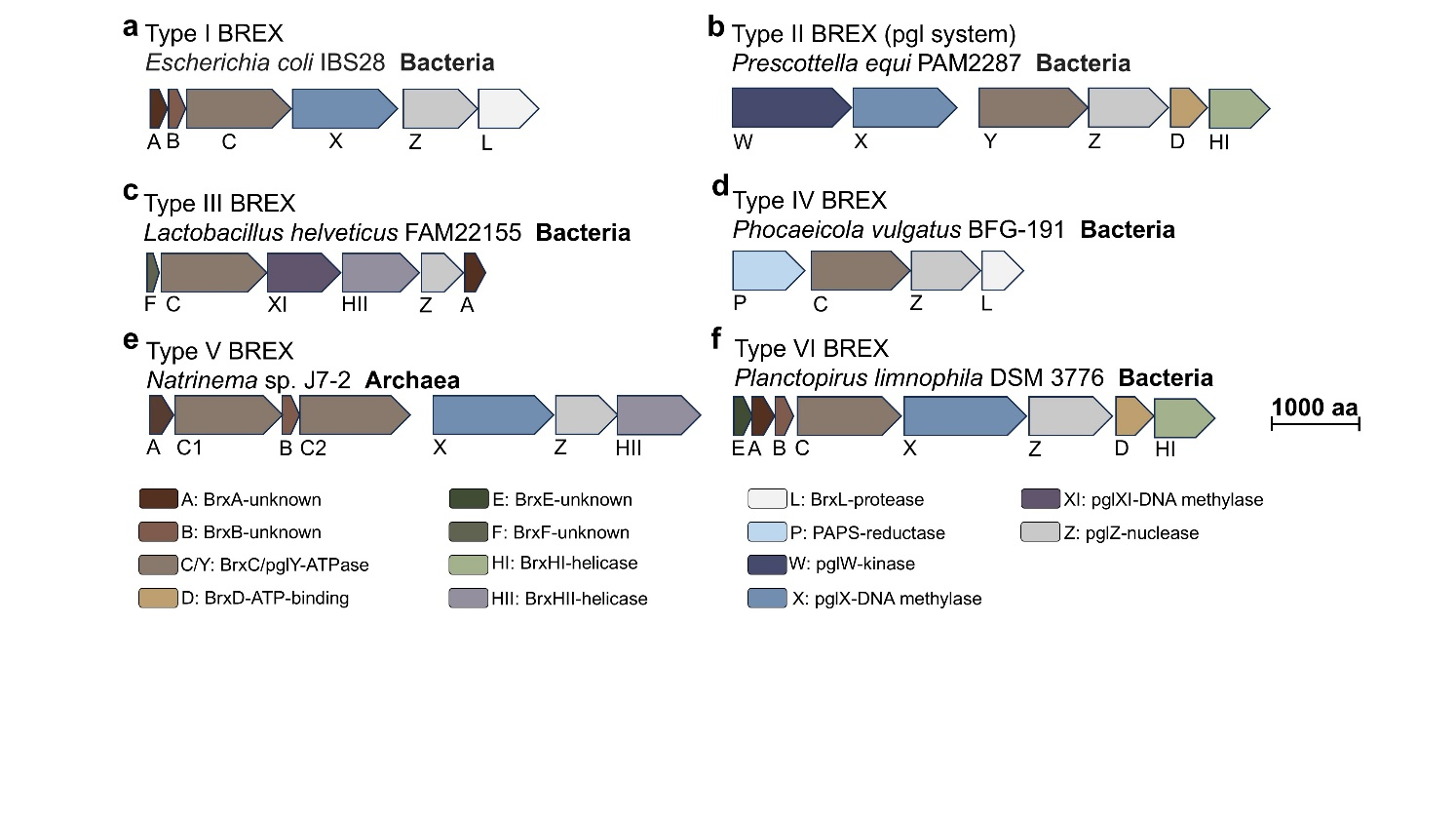

**Fig. S3 Representative examples of the six BREX subtypes.**

**a**, Type I BREX system from Escherichia coli IBS28. **b**, Type II BREX system (Pgl system) from Prescottella equi PAM2287. **c**, Type III BREX system from Lactobacillus helveticus FAM22155. **d**, Type IV BREX system from Phocaeicola vulgatus BFG-191. **e**, Type V BREX system from the archaeon N. *gari* J7-2. **f**, Type VI BREX system from Planctopirus limnophila DSM 3776.

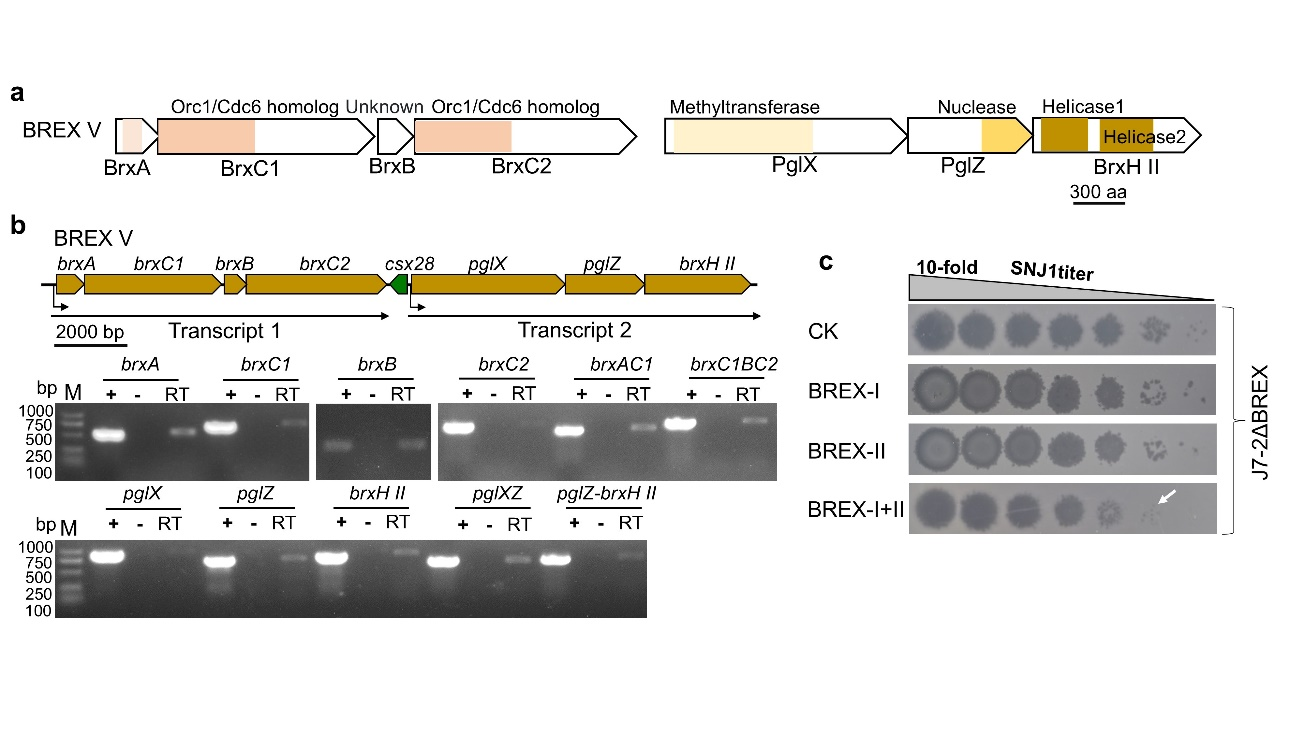

**Fig. S4 The haloarchaeal Type V BREX system contains two operons and both are necessary for its antiviral activity.**

**a**, Schematic representation of the two operons of the Type V BREX system in N. *gari* J7-2, with identified protein domains indicated. Scale bar, 2000 bp. **b**, Verification of the operon structure by co-transcription analysis. Top, gene organization of the Type V BREX system in N. *gari* J7-2. Bottom, co-transcription analysis of genes within the system. Total RNA from strain J7-2 was reverse transcribed, and the resulting cDNA was analyzed by PCR (RT-PCR) to determine the co-transcription status of adjacent genes. +, genomic DNA used as the template; −, RNA with gDNA removed used as the template; RT, cDNA generated by reverse transcription used as the template. **c**, Both operons of the Type V BREX system are required for antiviral activity. Operon I (pFJ6-BREX-I) together with pSNJ2-MCS-H (empty vector), pFJ6-MCS (empty vector) together with operon II (pSNJ2-BREX-II), or both operons I and II of the Type V BREX system were reintroduced into strain J7-2ΔBREX, and antiviral activity was subsequently assessed using serial dilutions of SNJ1. The strain containing both empty vectors served as the control. Representative images from three independent biological replicates are shown.

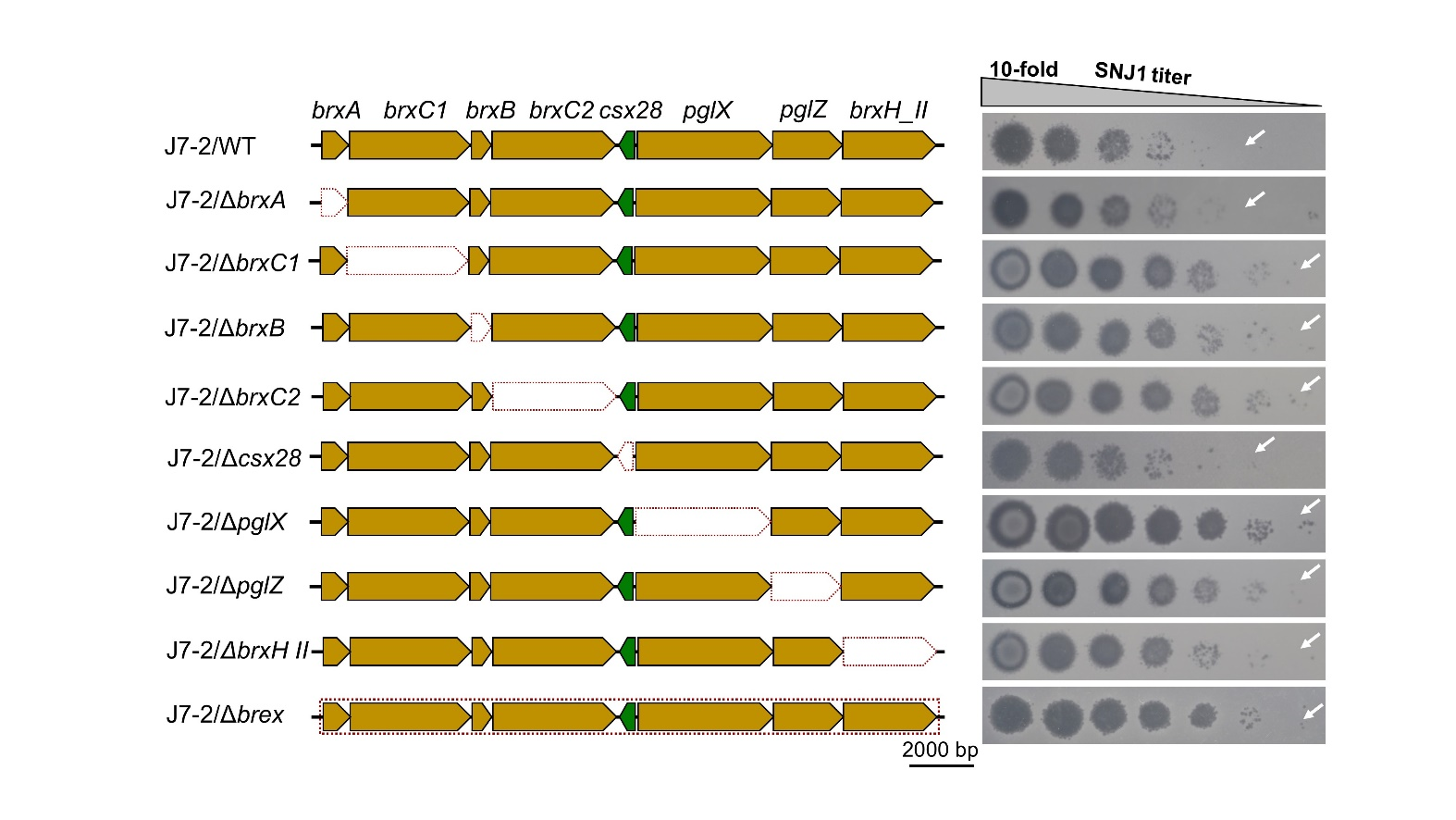

**Fig. S5. Effects of individual components of the Type V BREX system on antiviral activity.**

Left, schematic diagrams of individual deletion of the Type V BREX system. Right, antiviral activity assessed by serial dilution spotting of SNJ1; see Materials and Methods for details. The white arrows indicate the highest dilution at which plaques were still detectable. Representative images from three independent biological replicates are shown.

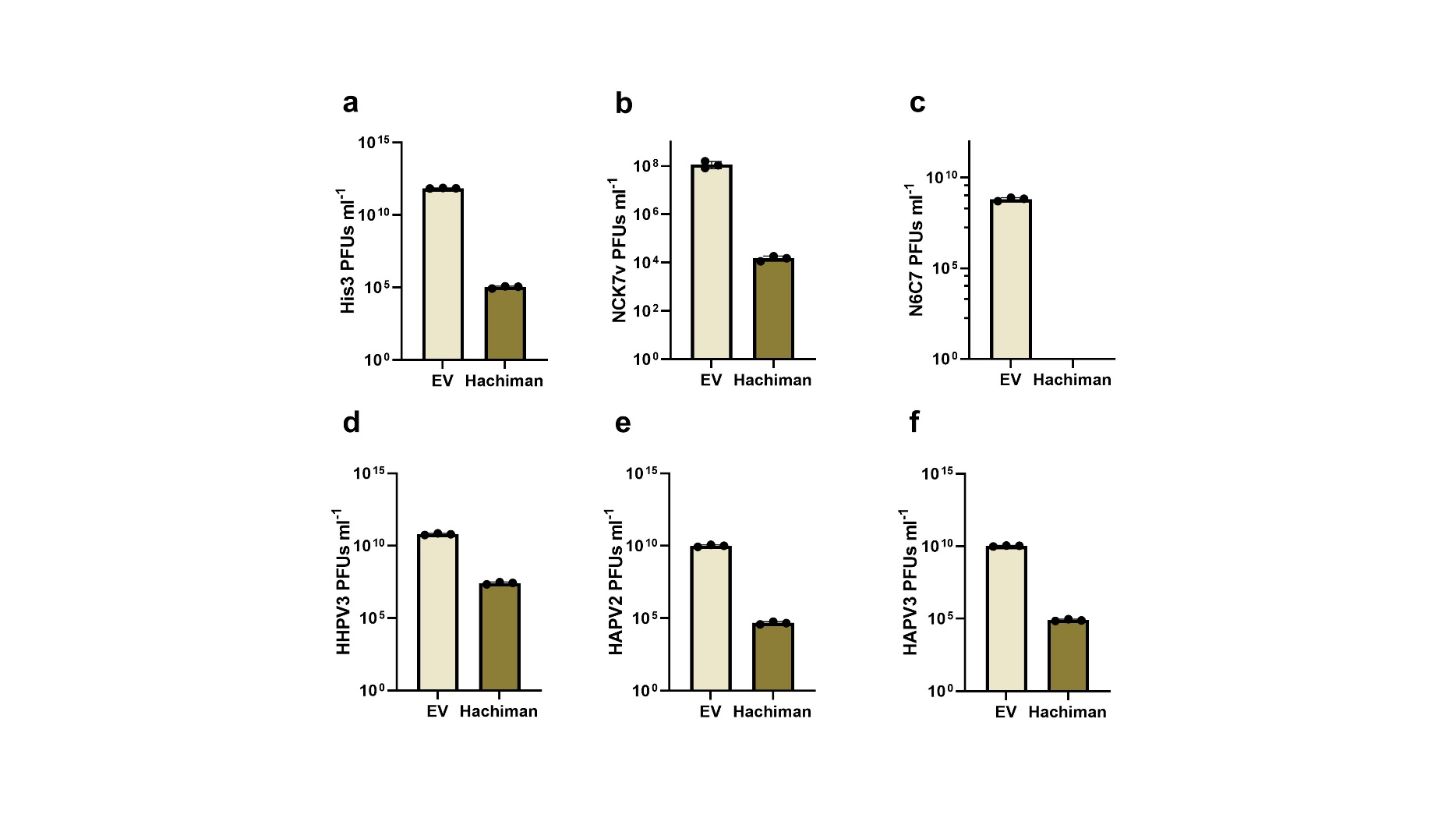

**Fig. S6. Broad-spectrum antiviral activity of the archaeal Hachiman system measured by plaque assays.**

Antiviral activity of the haloarchaeal Hachiman system in H. hispanica ATCC 33960 against His3 (**a**), NCK7v (**b**), N6C7 (**c**), HHPV3 (**d**), HAPV2 (**e**), and HAPV3 (**f**). Serial dilutions of the indicated archaeal viruses were mixed with strains carrying the Hachiman expression plasmid or the empty vector (CK) and used to prepare double-layer plates. Plaques were subsequently counted, and viral titers were indicated as plaque forming units per milliliter (PFU/mL). Notably, N6C7 did not form any plaques on lawns of the strain expressing the Hachiman system. The mean ± standard deviation of three independent biological replicates is shown together with individual data points.

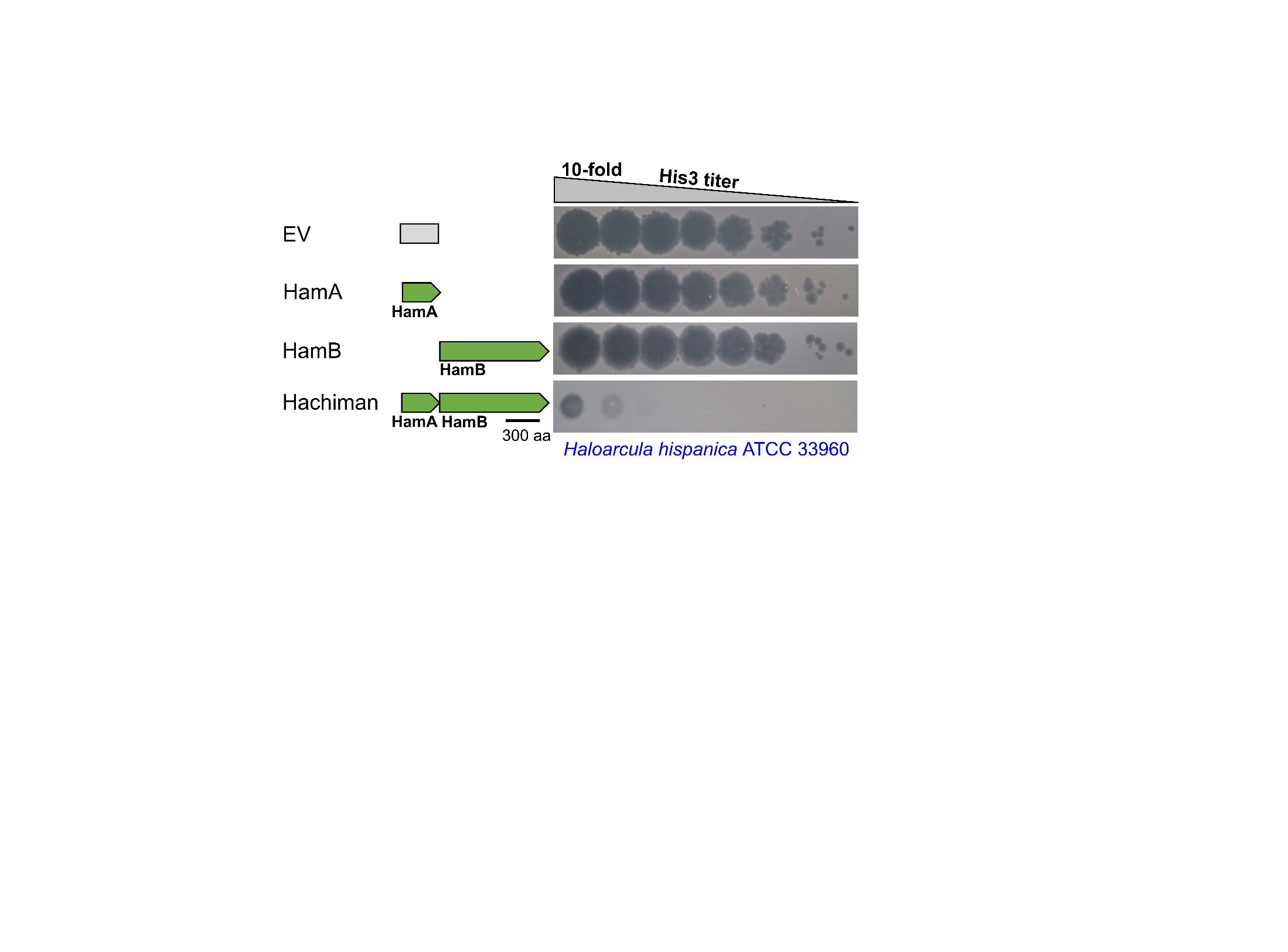

**Fig. S7. Both HamA and HamB are required for the antiviral activity of the Hachiman system.**

Strains carrying plasmid expressing HamA or HamB were used to prepare double-layer plates. Serial dilutions of His3 virus stock were spotted on the plates, incubated at 45°C for 72 h before photography. Strains carrying the empty vector and the complete Hachiman system served as the negative and positive controls, respectively. Representative images from three independent biological replicates are shown.

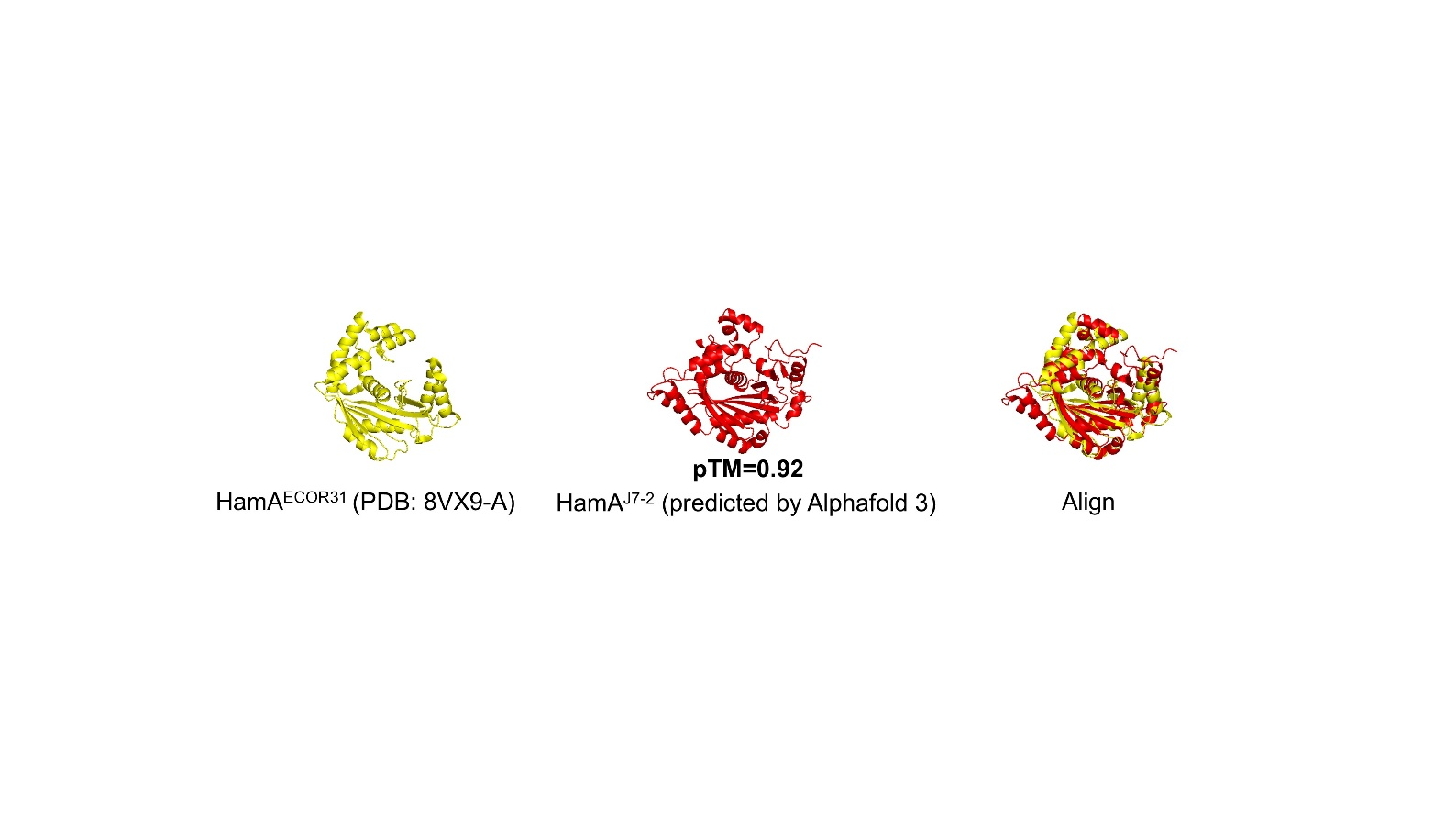

**Fig. S8. Structural comparison of HamA proteins from long and short Hachiman systems.**

Left: Structure of HamA from Escherichia coli ECOR31 (PDB: 8VX9, chain A; long Hachiman). Center: Structural model of HamA from N. *gari* J7-2 predicted using AlphaFold 3 (short Hachiman). Right: Structural alignment of the two HamA proteins using PyMOL v3.1.5.

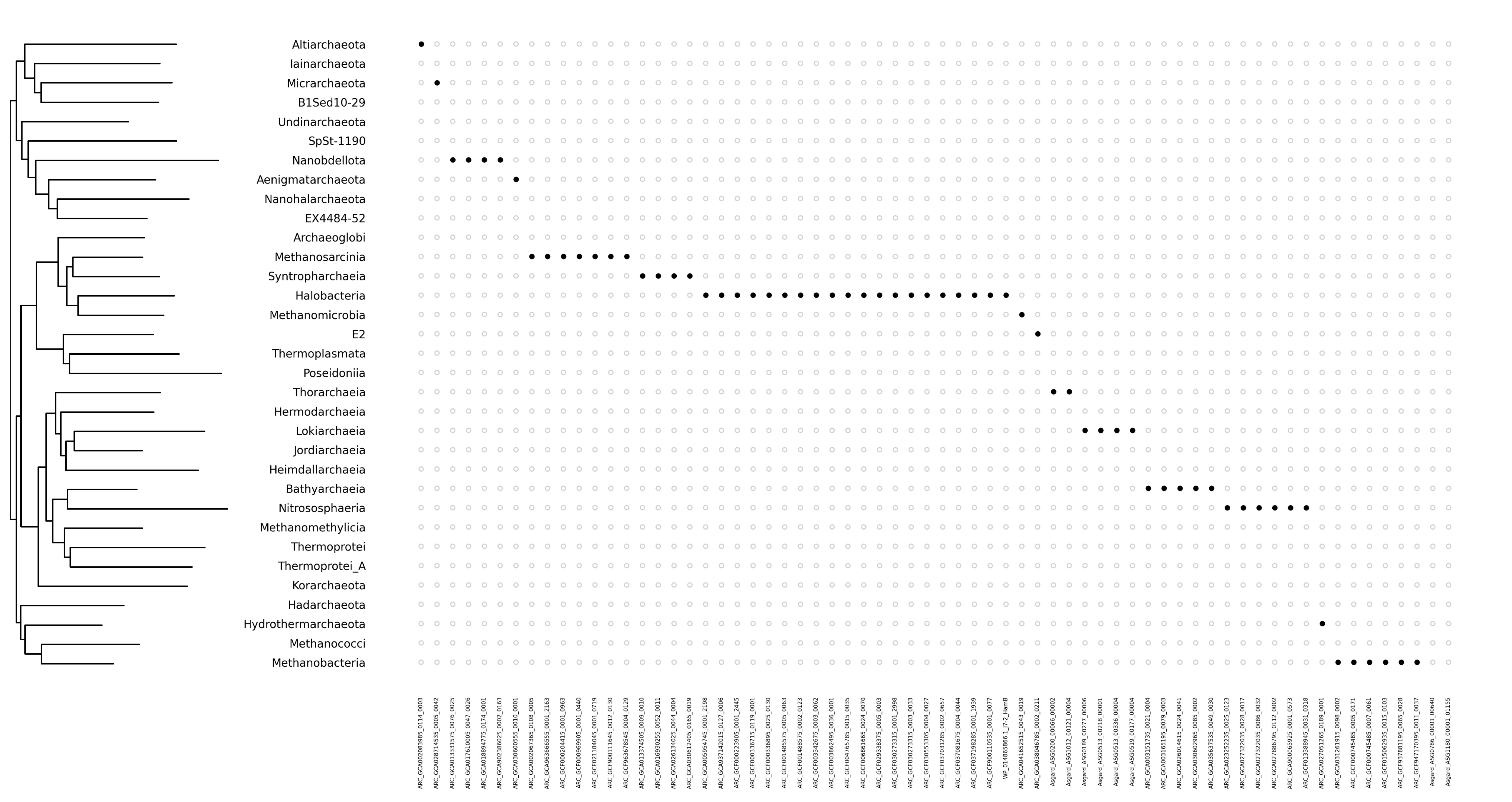

**Fig. S9. Distribution of short HamB homologs across archaeal lineages.**

The phylogenetic tree on the left shows the relationships among archaeal lineages, and the dot matrix on the right indicates the presence or absence of HamB homologs in individual genomes or assemblies. Filled black circles indicate genomes in which a J7-2 HamB homolog was detected, whereas open gray circles indicate its absence.

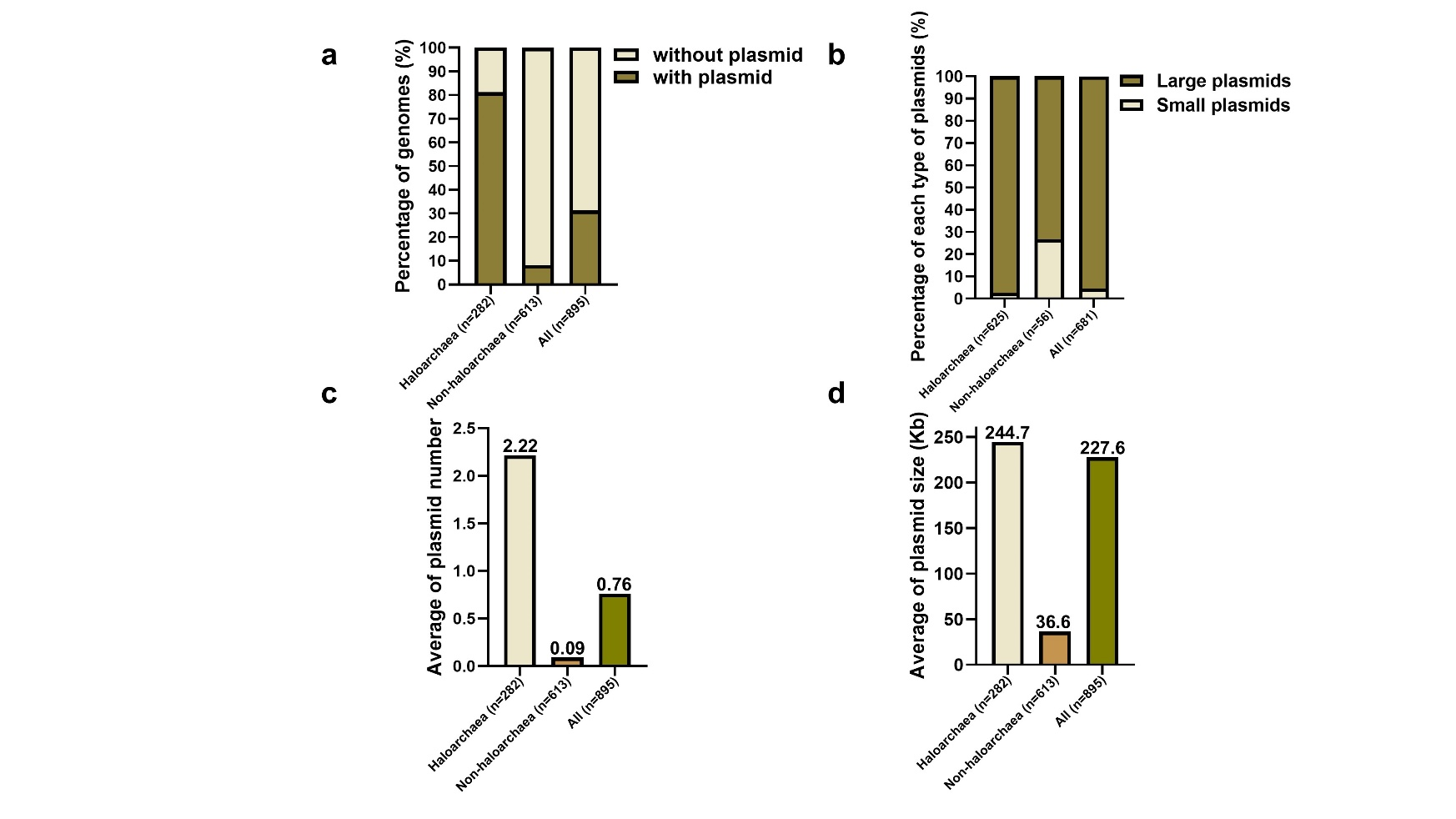

**Fig. S10. Analysis of plasmid occurrence across archaeal classes.**

**a**, Proportion of plasmid-containing strains within haloarchaea, non-haloarchaea and all archaea analyzed. **b**, Percentage of each type of plasmids in haloarchaea, non-haloarchaea and all archaea analyzed. **c**, Average number of plasmids per strain in haloarchaea, non-haloarchaea and all archaea analyzed, calculated by dividing the total number of plasmids by the total number of corresponding strains. **d**, Average plasmid size in haloarchaea, non-haloarchaea and all archaea analyzed, calculated by dividing the total plasmid length by the total number of corresponding plasmids.

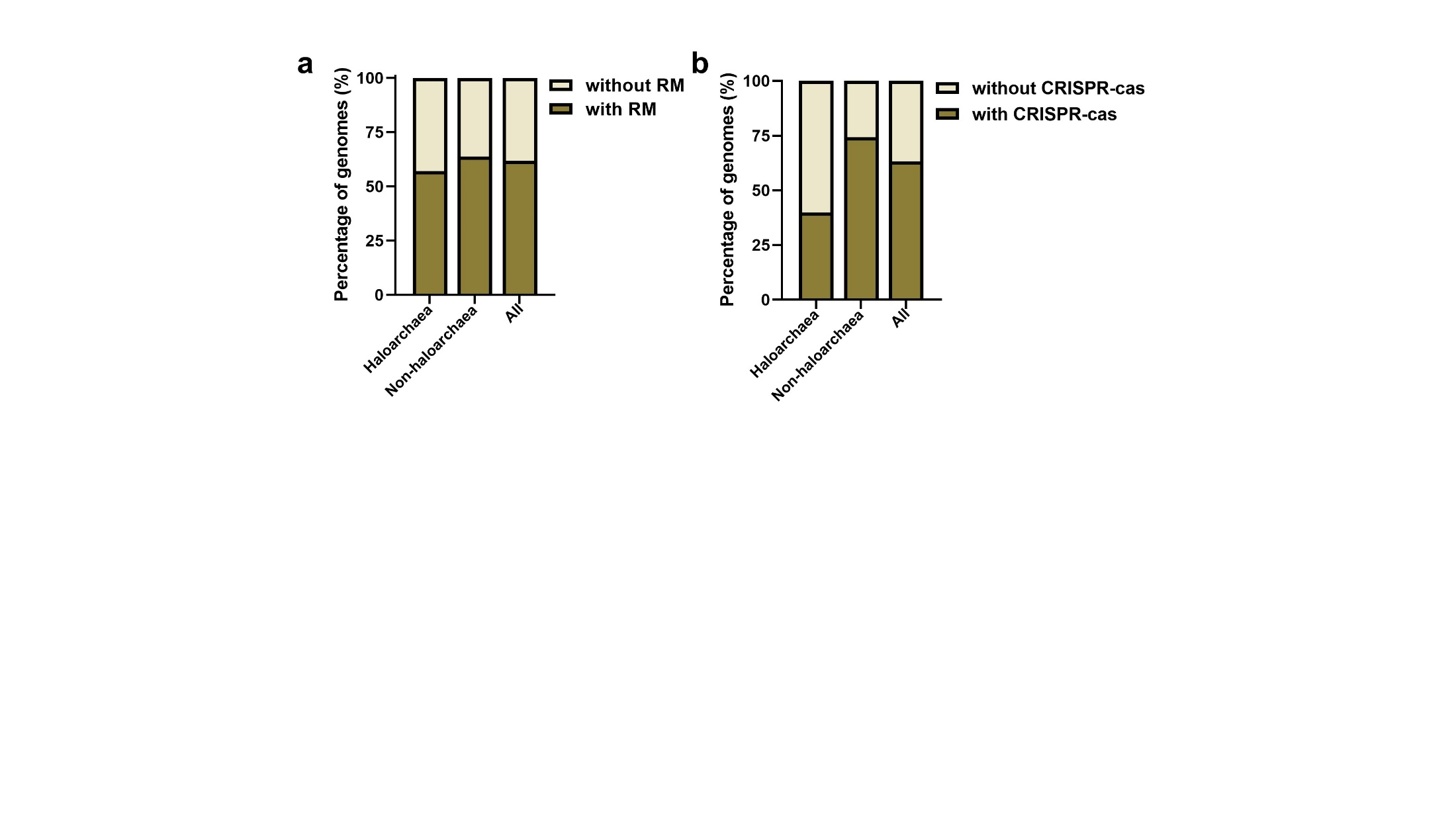

**Fig. S11. Prevalence of RM and CRISPR-Cas systems in archaea.**

**a**, Proportion of strains containing restriction-modification (RM) systems in haloarchaea, non-haloarchaea, and all archaea analyzed. **b**, Proportion of strains containing CRISPR-Cas systems in haloarchaea, non-haloarchaea, and all archaea analyzed.

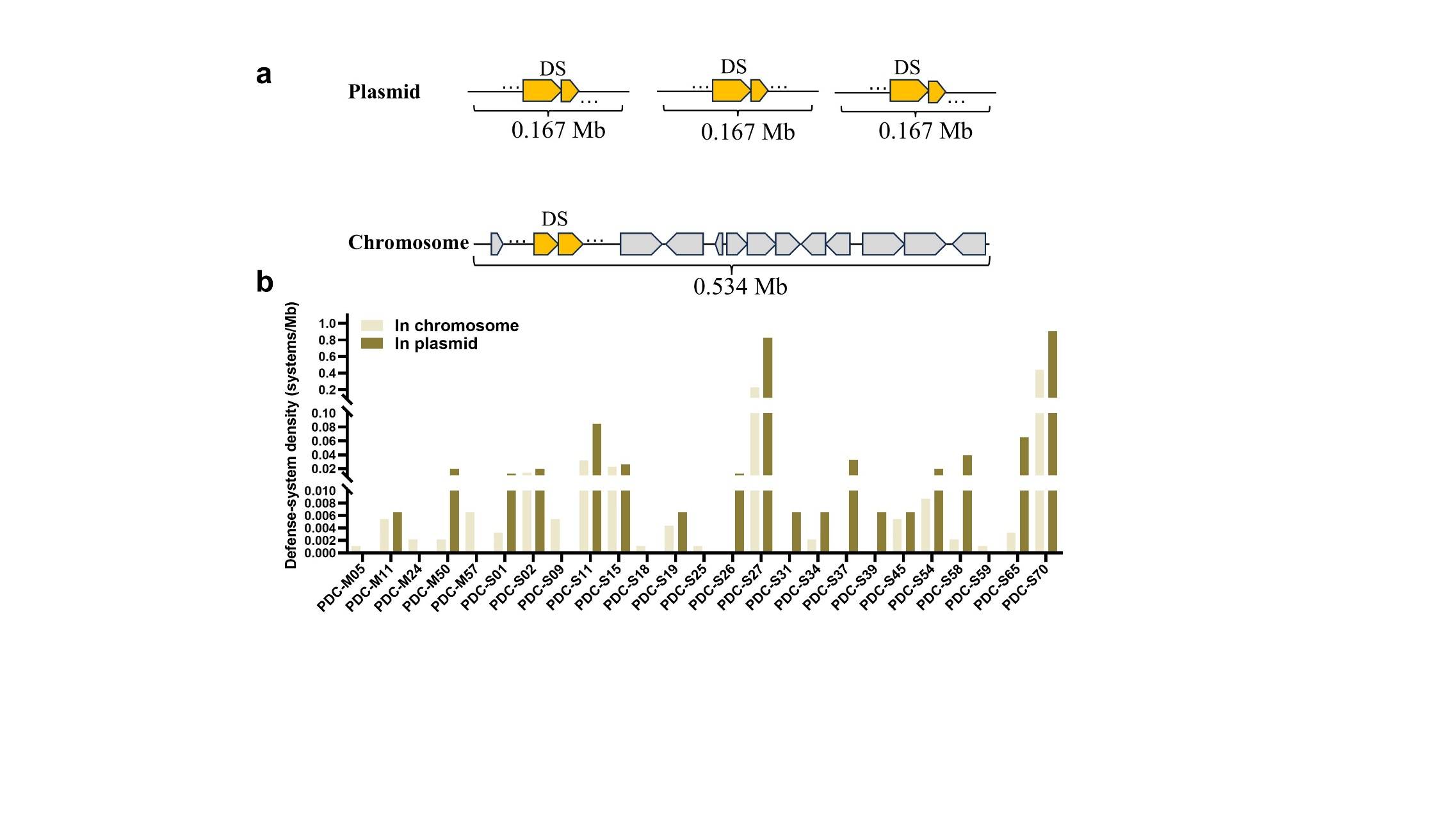

**Fig. S12. Distribution of defense systems in 282 haloarchaeal strains.**

**a**, Schematic representation of the distribution of defense systems in chromosomes and plasmids in haloarchaea. On average, one defense system occurs per 0.534 Mb in chromosomes and per 0.167 Mb in plasmids. DS, defense system. **b**, Distribution densities of PDC defense systems across 282 haloarchaeal strains. The distribution density is expressed as the number of each defense system per megabase (Mb) of sequence in haloarchaea. See Materials and Methods for details of the calculation. PDC, Phage Defense Candidate.

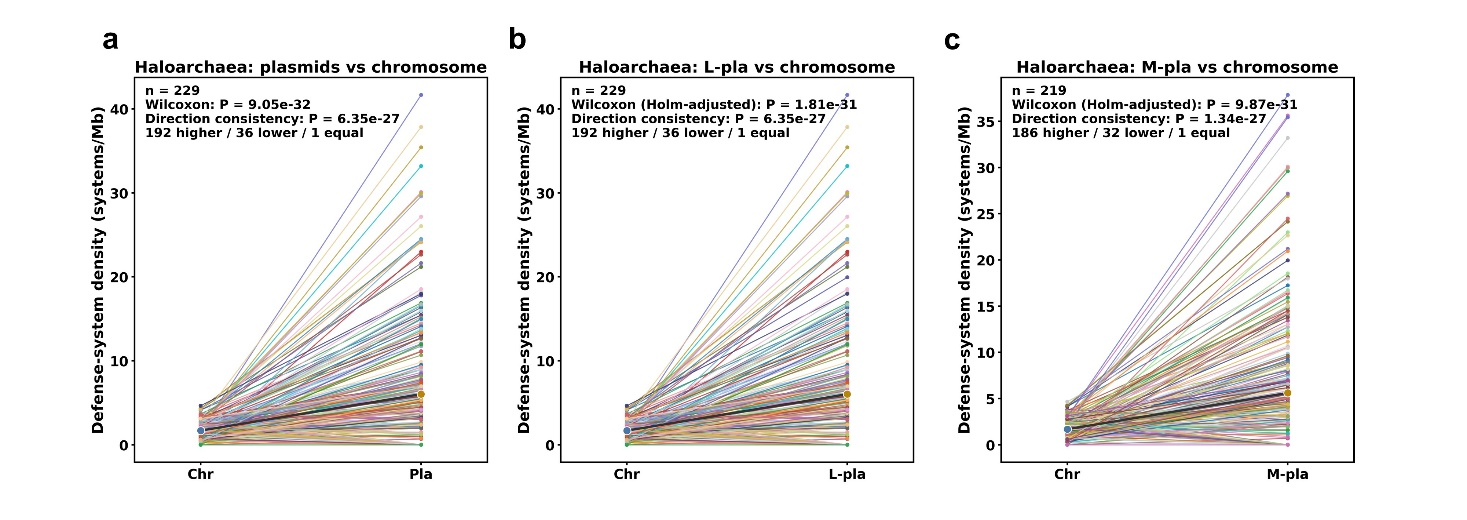

**Fig. S13. per-genome paired comparisons of defense-system densities in haloarchaea.**

**a**, Chromosomes versus all plasmids (n = 229).

**b**, Chromosomes versus large plasmids (>10 kb; n = 229).

**c**, Chromosomes versus megaplasmids (>100 kb; n = 219).

Each line connects genomic compartments from the same genome. P values shown in each panel were obtained using two-sided paired Wilcoxon signed-rank tests and two-sided binomial sign tests for direction consistency. Wilcoxon P values in (**b**) and (**c**) were Holm-adjusted. Chr: Chromosomes; Pla: plasmids; L-pla: Large plasmids; M-pla: megaplasmids.

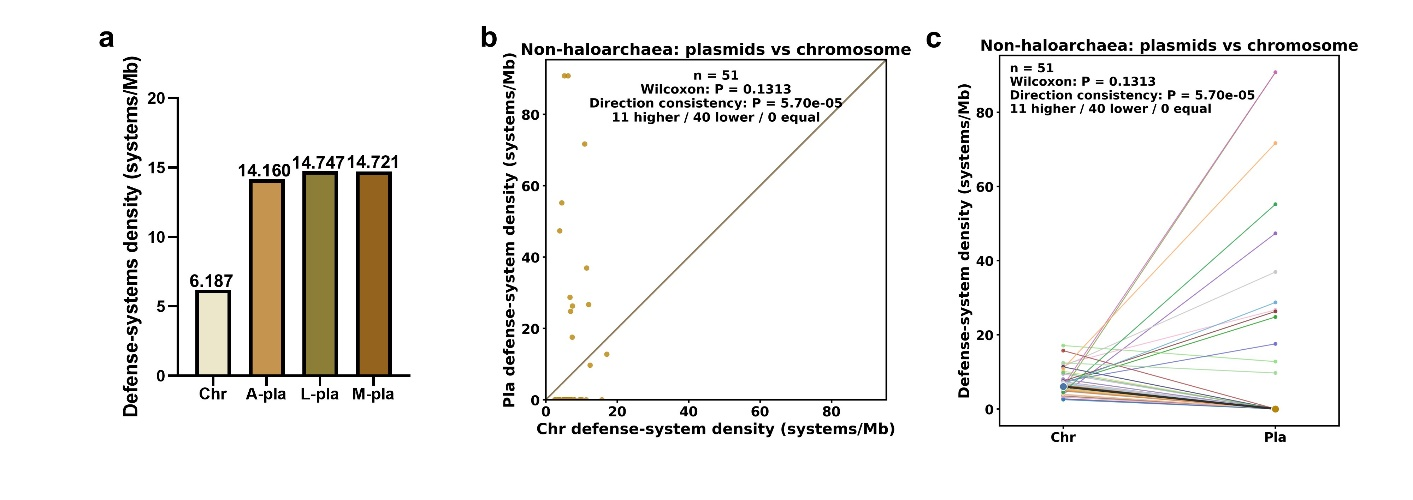

**Fig. S14. Defense-system distribution in plasmids of non-haloarchaea.**

**a**, Aggregate defense-system densities in chromosomes, all plasmids, large plasmids (>10 kb), and megaplasmids (>100 kb). Aggregate values are descriptive.

**b**, Genome-level XY scatter comparison between chromosome- and plasmid-associated defense-system densities in 51 plasmid-bearing non-haloarchaeal genomes. The diagonal line represents x = y.

**c**, Paired-line representation of the same 51 genomes. Each line connects chromosome and plasmid densities from the same genome.

P values shown in (**b**) and (**c**) were obtained using a two-sided paired Wilcoxon signed-rank test and a two-sided binomial sign test for direction consistency. Chr: Chromosomes; Pla: plasmids; A-pla: All plasmids; L-pla: Large plasmids; M-pla: megaplasmids.

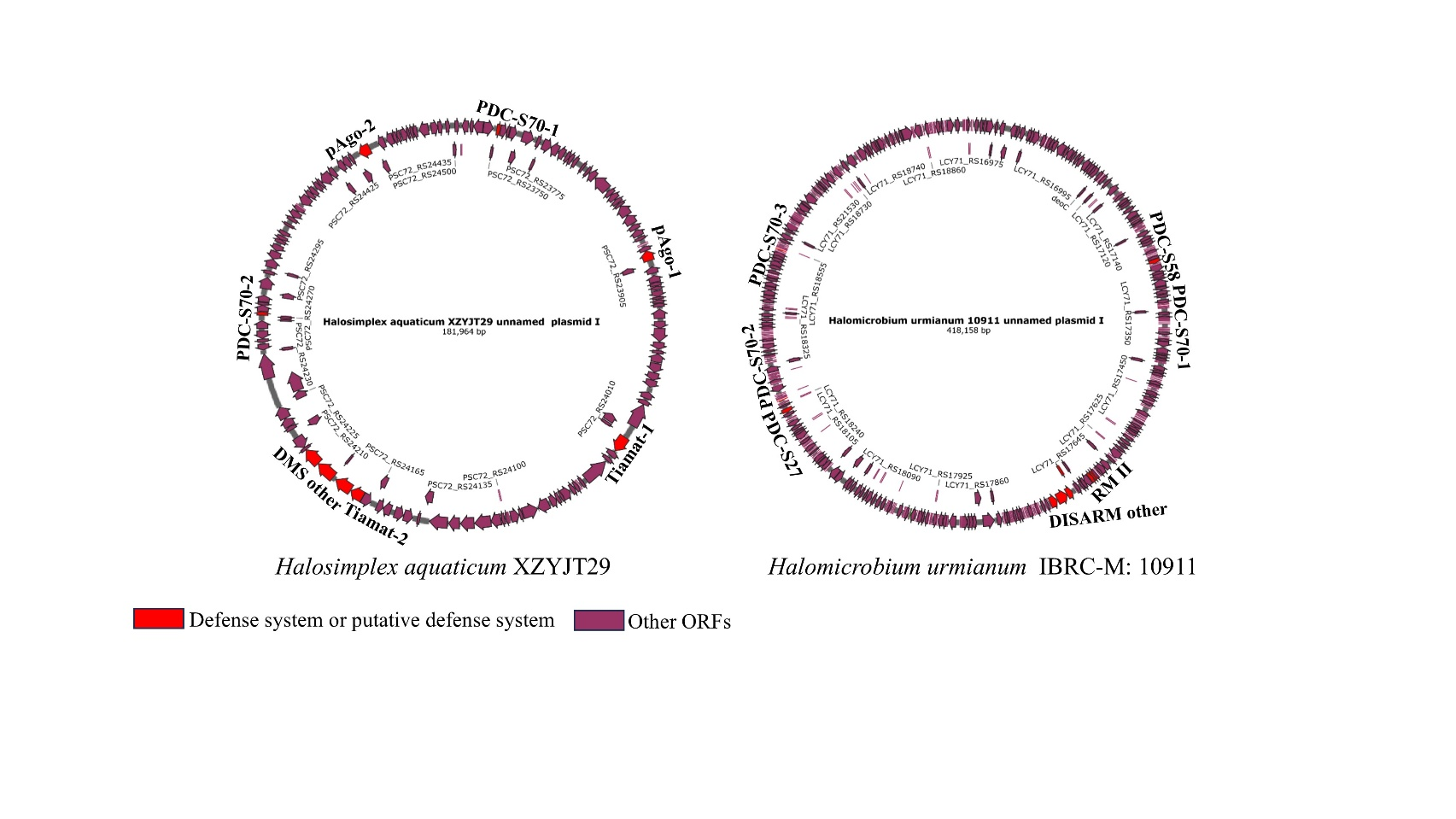

**Fig. S15 Additional representative instances of haloarchaeal plasmids containing diverse defense systems.**

Left, a plasmid from Halosimplex aquaticum XZYJT29 harboring seven defense systems. Right, a plasmid from Halomicrobium urmianum IBRC-M 10911 harboring seven defense systems. The defense systems are colored red and noted.
